# HLA class I anchor architecture determines which ERAP1 and ERAP2 trimming preferences reach the cellular peptide repertoire

**DOI:** 10.64898/2026.11.29.770093

**Authors:** Amir Asiaee, Matthew S. Krantz, Simon A. Mallal, Elizabeth J. Phillips

**Author notes:** Correspondence (A.A.), (E.J.P.).

## Abstract

Common variants in *ERAP1* and *ERAP2* modify risk of ankylosing spondylitis, Behçet disease, psoriasis, and birdshot chorioretinopathy selectively in carriers of specific human leukocyte antigen (HLA) class I alleles, yet how in vitro trimming preferences translate into cellular peptide presentation across alleles remains uncertain. Integrating 20 paired comparisons across seven public human immunopeptidome cohorts with 200,801 single-allele reference ligands spanning 92 classical HLA class I alleles, we show that HLA anchor architecture governs which ERAP1 and ERAP2 trimming preferences surface in cells and which comparisons can detect them. Lowering ERAP1 or ERAP2 activity enriched readily cleaved N-terminal residues in five of six single-enzyme isogenic perturbations, although in *ERAP2*-knockout birdshot donor cells, alanine-initiated peptides accumulated nearly as strongly as arginine-initiated peptides despite sitting at the single-residue fluorogenic assay floor. Without retuning, predefined in vitro ERAP1 cleavage rates transferred to an independent HAP1 *ERAP1*-knockout cohort under basal and interferon-*γ*-stimulated conditions, reproducing the allele-specific trimming hierarchy HLA-B*40:01 > HLA-A*02:01 > HLA-C*03:04. On Behçet disease-associated HLA-B*51:01, an apparently reversed pooled *ERAP1*-knockout effect flipped positive within the dominant proline-at-position-2 submotif, a Simpson’s paradox driven by redistribution toward alanine-at-position-2 peptides. Across the 92 alleles, basic N-terminal prevalence spanned nearly 100-fold (0.41% on HLA-B*51:01 to 38.2% on HLA-A*03:01), bounding whether enzyme preferences can be detected, while co-expressed donor genotypes shifted HLA-C*03:04 assignment recall 12-fold. Interpreting *ERAP1* and *ERAP2* epistasis in human disease therefore requires allele- and submotif-resolved models calibrated to HLA anchor composition and donor genotype.

## 1 Introduction

Human genetics documents pervasive gene–gene epistasis between endoplasmic reticulum aminopeptidases and human leukocyte antigen (HLA) class I alleles across inflammatory, infectious, and iatrogenic traits.^1;2^ Common variants in *ERAP1* (MIM: 606832) modify risk of ankylosing spondylitis (MIM: 106300) selectively in HLA-B*27 carriers, ^3^ interact epistatically with HLA-B*51 in Behçet disease (MIM: 109650), ^4^ and modify psoriasis (MIM: 177900) susceptibility in HLA-C*06:02 carriers. ^5^ Additional *ERAP1* signals act across four class I risk alleles via a 5^′^ untranslated region variant in frontal fibrosing alopecia ^6^ and track tolerance to the antiretroviral drug abacavir in HLA-B*57:01 carriers, where abacavir binds non-covalently within the F pocket to remodel the presented self-peptide repertoire and hypoactive *ERAP1* allotypes are enriched among drug-tolerant individuals compared with abacavir-hypersensitive HLA-B*57:01 carriers. ^7–9^ In parallel, *ERAP2* (MIM: 609497) is maintained under balancing selection as two near-equifrequent haplotypes worldwide; haplotype B carries the splice-altering polymorphism rs2248374-G, which introduces a premature stop codon and nonsense-mediated decay so that roughly one quarter of individuals express no full-length ERAP2. ^10;11^ Functional *ERAP2* expression drives susceptibility to birdshot chorioretinopathy (MIM: 605808), where more than 95% of patients carry HLA-A*29:02, ^12;13^ associates with ankylosing spondylitis in both HLA-B*27-positive and HLA-B*27-negative patients, ^14^ and interacts with class I genotypes to shape HIV-1 adaptation. ^15^ Across these MHC-I-opathies^2^ and drug-hypersensitivity reactions, the genetic effect of an aminopeptidase variant is conditional on which HLA class I allele an individual carries.

The molecular route from aminopeptidase genotype to disease risk passes through the peptide-loading pathway. Proteasomal cleavage converts cytosolic proteins into N-terminally extended peptide precursors that enter the endoplasmic reticulum (ER) through the transporter associated with antigen processing (TAP), where ERAP1 and ERAP2 remove single N-terminal (P1) residues in direct kinetic competition with each HLA class I binding groove. ^1;11;16^ The two paralogs are not functionally interchangeable: ERAP1 acts as a molecular ruler via a C-terminal regulatory site that trims precursors of ten or more amino acids efficiently while sparing 8–9-mer ligands,^17^ whereas ERAP2 lacks the corresponding length-sensing site and processes substrates of nine residues or shorter at least as efficiently as longer ones. ^18^ The two enzymes can also assemble into heterodimers with concerted trimming properties, ^19;20^ trim N-terminally exposed precursors partially dissociated from the HLA class I groove, ^20;21^ and fail to cleave X-Pro peptide bonds efficiently.^1;22^ Because each HLA class I allele imposes distinct chemical preferences at the N-terminal P1 and primary anchor P2 positions, the same catalytic preference can encounter very different substrate pools across alleles.

Biochemical specificity scales are widely used to anticipate how aminopeptidase variation reshapes presented peptides, yet differences in test-tube substrate chemistry and human enzyme polymorphism complicate translating in vitro rates into cellular predictions across the two enzymes. Purified ERAP1 cleavage rates derive largely from sixteen N-terminal residues assayed on intact 9-mer *X*-SIINFEKL peptides with a single recombinant enzyme, ^22^ supplemented by matched peptide ratios. ^23^ By contrast, continuous ERAP2 specificity was measured on single-residue fluorogenic coumarin substrates (*X*-ACC), yielding seven above-floor residues (six distinct positive rates, as histidine and glutamine share a rate) plus thirteen residues at an operational floor.^24^ Both enzymes are also polymorphic in ways that alter substrate specificity rather than uniform catalytic rate: the common *ERAP2* coding variant rs2549782 (N392K) induces an S1 specificity switch in which the 392N allotype removes hydrophobic N-terminal residues up to two orders of magnitude faster than 392K while processing basic residues similarly,^25^ and common ERAP1 allotypes exhibit substrate-dependent activity rankings spanning up to 60-fold, with the autoimmunity-protective allotype 10 displaying distinct kinetic behavior.^26;27^ Crystal structures of ERAP2 bound to phosphinic inhibitors further show P1^′^ and P2^′^ contacts in shallow pockets adjacent to the catalytic zinc, ^28^ raising the possibility that single-residue coumarin substrates omit backbone interactions present in cellular peptides.

Cellular immunopeptidomics studies have begun to map these allele-specific effects, yet methodological constraints complicate cross-study synthesis. Individual perturbation studies linked ERAP2 expression to allele-specific repertoire shifts, ^29^ documented strong alanine and basic-residue accumulation on HLA-A29, ^30^ and characterized Pro2/Ala2 submotif remodeling alongside clone-level variation in HLA-B*51:01, ^31^ but each examined a single cellular system in isolation. Meanwhile, standard computational antigen-presentation predictors such as MHCflurry,^32^ which pairs an allele-independent processing module with allele-conditioned binding, NetMHCpan, ^33^ which learns allele-conditioned eluted-ligand motifs, and earlier transport models ^34^ omit *ERAP1* /*ERAP2* genotype as an input and therefore cannot predict how enzyme variation or deletion alters presentation. ^35^ Multi-allelic mixing adds a further hurdle: across 34 primary human keratinocyte donors, *ERAP2*-dependent peptide differences were masked in bulk six-allele captures and emerged only after stratifying ligands onto HLA-C*06:02, ^36^ underscoring why multi-allelic deconvolution must be calibrated and why allele-targeted isolation is increasingly used. ^37^ Consequently, how reliably purified-enzyme cleavage weights predict cellular ligand remodeling across diverse HLA class I alleles—and where experimental and deconvolution limits intervene—remains unresolved.

Here, we integrated twenty paired condition comparisons (spanning enzyme knockouts, allotype substitutions, rescue experiments, cross-donor pairs, and clonal or batch controls) across seven public mass spectrometry (MS) cohorts, including an independent out-of-sample validation in basal and interferon-*γ* (IFN-*γ*)-stimulated HAP1 *ERAP1*-knockout cells,^38^ with a baseline catalog of 200,801 peptides (130,606 distinct sequences) eluted from engineered cell lines expressing one classical HLA class I allele at a time across 92 alleles (Figure 1).^39;40^ We found that continuous in vitro ERAP2 cleavage rates tracked ligand remodeling on anti-HLA-A29 and pan-HLA captures, while single-residue coumarin rates placed alanine at the assay floor despite strong cellular accumulation of alanine-initiated ligands. Predefined in vitro ERAP1 cleavage rates transferred without retuning to an independent knockout cohort with the same allele ordering across basal and IFN-*γ* states, and P2-anchor stratification resolved an apparent inverse *ERAP1*-knockout slope on HLA-B*51:01 into a positive within-Pro2 gradient masked by Pro2-to-Ala2 redistribution. Finally, co-expressed donor genotype and allele P1 substrate coverage bounded multi-allelic assignment recall and residualized P1 substrate variation (design information). Altogether, the anchor architecture of an HLA class I allele appears to decide which aminopeptidase preferences are visible in its cellular repertoire and which genetic comparisons can detect them.

**Figure 1:**
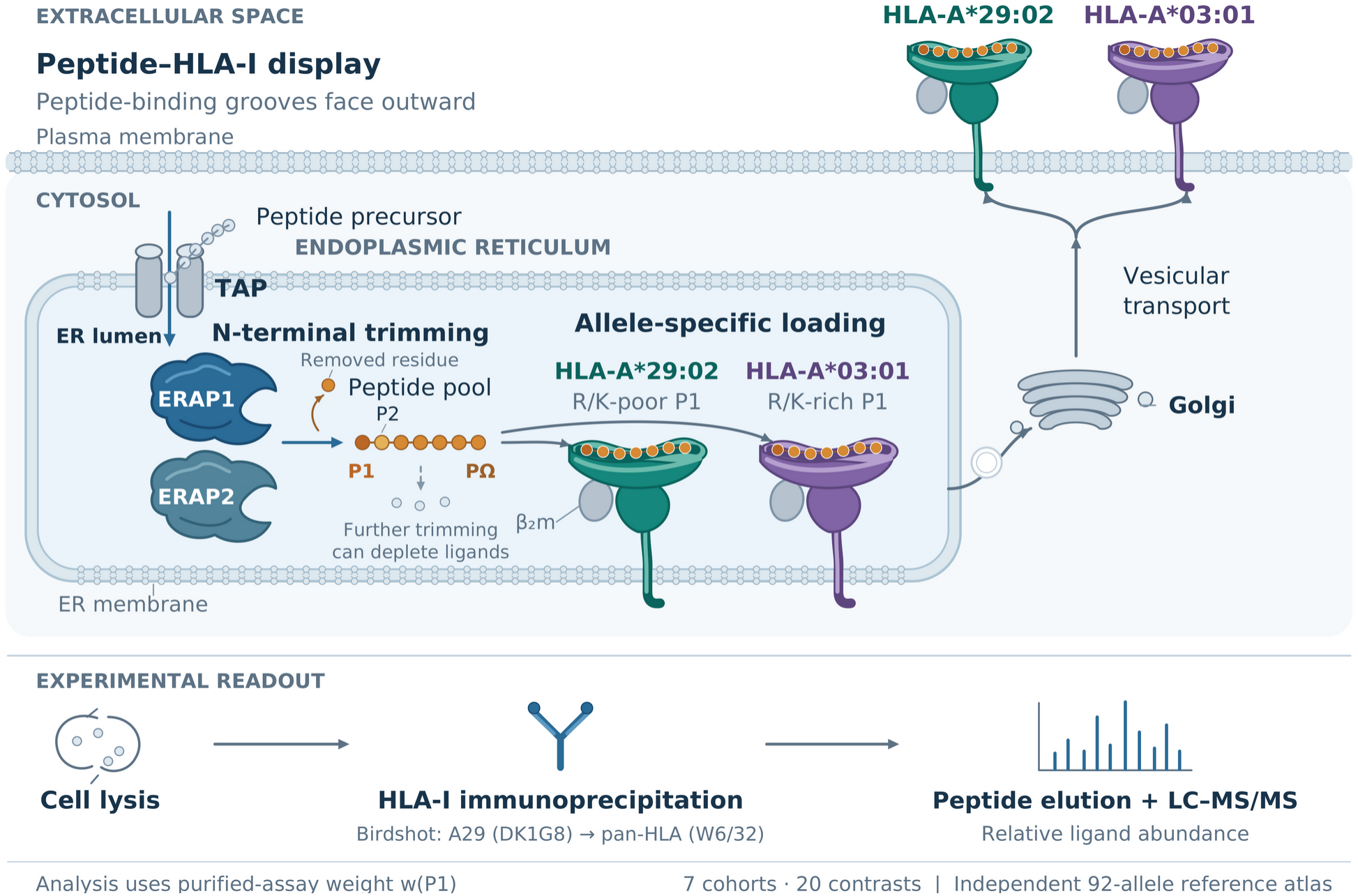
Endoplasmic reticulum peptide trimming, HLA class I presentation, and immunopeptidomic study design. Cytosolic peptide precursors enter the endoplasmic reticulum (ER) lumen through TAP, undergo N-terminal trimming by ERAP1 and ERAP2 from P1 toward PΩ at predefined in vitro cleavage rate *w*(P1) (with further trimming capable of depleting ligands), load selectively onto *β*_2_-microglobulin (*β*_2_m)-associated HLA class I molecules contrasting basic-poor HLA-A*29:02 with basic-rich HLA-A*03:01, and traffic via the Golgi and vesicular transport to the plasma membrane with outward-facing binding grooves. Cell lysis, HLA-I immunoprecipitation (for example, serial anti-HLA-A29 DK1G8 then pan-HLA W6/32 in the Birdshot LCL), peptide elution, and LC-MS/MS were integrated across seven cohorts (twenty paired comparisons) and the 92-allele reference atlas. ERAP, endoplasmic reticulum aminopeptidase; HLA, human leukocyte antigen; IP, immunoprecipitation; TAP, transporter associated with antigen processing.

## 2 Material and methods

### 2.1 Experimental design, data provenance, and statistical rationale

We assembled and reanalyzed seven published quantitative human HLA class I immunopeptidome deposits comprising 81 label-free, data-independent acquisition (DIA), or spectral-count liquid chromatography–tandem mass spectrometry (LC-MS/MS) runs and four pre-lysis stable isotope labeling by amino acids in cell culture (SILAC) immunoprecipitation exports across twelve cell-line conditions, structured into eighteen discovery comparisons plus two independent out-of-sample validation conditions (with PXD007679 supplying both the PF97387 rescue panel and the GM donor pair; Table 1; Tables S2 and S9). Our compendium spans isogenic CRISPR-Cas9 knockouts, ^30;31;35;38^ isogenic lentiviral ERAP2 restoration, ^29^ an isogenic ERAP1 allotype reconstitution panel, ^41^ and two cross-donor lymphoblastoid panels. ^29;42^ We excluded pharmacological inhibitor studies from the genetic contrasts because allosteric ERAP1 inhibition and genetic deletion remodel immunopeptidomes and proteomes through distinct mechanisms. ^43;44^ Baseline allele features were derived exclusively from an independent single-allele reference catalog (engineered cells expressing one classical HLA class I allele at a time in a shared baseline background) of 200,801 MS-identified ligands across 92 classical HLA class I alleles, ^39;40^ ensuring zero sample overlap between reference features and perturbation outcomes.

**Table 1:** Summary of public mass spectrometry immunopeptidome cohorts, accessions, and identification false discovery rate thresholds.

| Cohort and accession | Cellular system | Perturbation and capture design | Search engine, quantification, and identification FDR<sup>a</sup> | Design class |
|---|---|---|---|---|
| Venema Birdshot SILAC panel (PXD024109; Zenodo 3833697, 3833784, 3833778, 3833791)<sup>30</sup> | Birdshot EBV-LCL, six HLA-I alleles (HLA-A*29:02+) | Isogenic CRISPR ERAP2 KO vs. WT, mixed pre-lysis; 2 biological replicates × serial DK1G8 (anti-A29) and W6/32 (pan-HLA) IPs | Proteome Discoverer 2.1 / Mascot Percolator SILAC L/H ratio; 1% peptide FDR (*q* < 0.01) | Isogenic, natural line |
| Guasp HLA-B*51:01 knockout panel (PXD012348)<sup>31</sup> | 721.221–HLA-B*51:01 single-allele transfectant | Isogenic WT, ERAP1 KO, ERAP2 KO, and two ERAP1/2 double-KO clones (#1, #19); 3 replicates per genotype, W6/32 IP | MaxQuant 1.5.8.3 / Andromeda label-free (2,642 peptides, 8–14 aa); 5% PSM FDR, 1% site FDR | Isogenic, transfectant + clone control |
| Nikopaschou A-375 allotype panel (PXD066752)<sup>41</sup> | A-375 melanoma, six HLA-I alleles | ERAP1 allotype 10 (hypoactive) vs. allotype 2 in ERAP1-KO A-375; 3 biological × 2 technical DIA runs, W6/32 IP | FragPipe v22 (MSFragger / DIA-NN; 2,325 peptides); 1% PSM, ion, and peptide FDR | Isogenic, natural line |
| Sanz-Bravo PF97387 rescue panel (PXD007679, 9-run)<sup>29</sup> | PF97387 LCL (ERAP2−), three HLA-I alleles | Isogenic mock (GFP) and parental vs. GFP-ERAP2 transduced; 3 preparations per arm, anti-HLA-A mAb 108-2C5 | MaxQuant 1.5.0.25 / Andromeda label-free (6,858 peptides); 5% PSM FDR, 1% site FDR | Isogenic, enzyme gain |
| Shapiro HAP1 knockout panel (PXD056426)<sup>35</sup> | HAP1 near-haploid, three HLA-I alleles | Isogenic ERAP1 KO vs. WT within an 11-gene APPM KO panel; 3 biological × 2 technical DIA runs, W6/32 IP | FragPipe v22.0 (MSFragger / DIA-NN; 19,110 peptides across 12 runs); 1% PSM/peptide and DIA-NN precursor FDR (*Q* ≤ 0.01) | Isogenic, natural line |
| Aranha HAP1 cytokine panel (PXD085470)<sup>38</sup> | HAP1 near-haploid, three HLA-I alleles | Isogenic ERAP1 KO vs. WT under basal (UNT) and IFN-γ-stimulated states; 3 replicates per arm (12 runs), W6/32 IP | PEAKS spectral counts (43,564 raw 8–14 aa identifications; 5,060 basal and 11,861 IFN-γ retained in ≥ 2 runs/arm); 1% FDR | Independent out-of-sample validation |
| Sanz-Bravo HLA-B*27:05 haplotype panel (PXD008500)<sup>42</sup> | Four HLA-B*27:05+ LCLs (6370, LG2, C1R05, P50) | Natural homozygous ERAP1 haplotypes (Hap2, Hap3, Hap8, Hap10); 3 preparations per line, P50 acquired in two batches, ME1 IP | MaxQuant 1.5.0.25 / Andromeda label-free (11,842 peptides); 5% PSM FDR, 1% site FDR | Cross-line + batch control |
| Sanz-Bravo GM donor pair (PXD007679, 6-run)<sup>29</sup> | GM19397 and GM19452 LCLs (HLA-A*29:02+) | Natural ERAP2− vs. ERAP2+ across two donors matched at ERAP1 Hap2/Hap2; 3 preparations per line, mAb 108-2C5 | MaxQuant 1.5.8.3 / Andromeda label-free (5,272 peptides); 5% PSM FDR, 1% site FDR | Cross-line |
| Sarkizova–Abelin mono-allelic atlas<sup>39;40</sup> | 92 classical HLA-I mono-allelic repertoires | Unperturbed baseline reference corpus curated in MHCflurry 2.2.0 | Spectrum Mill target-decoy MS ligand lists (200,801 allele–peptide entries; 130,606 sequences); < 1% PSM FDR and allele-specific filtering | Reference features only |

<sup>a</sup>In unspecific MaxQuant immunopeptidome searches (PXD012348, PXD007679, PXD008500) and canonical FragPipe searches (PXD056426), protein-level FDR was disabled (1.0) per standard MHC peptidomics practice, with reverse hits and contaminants removed. Reported aminopeptidase genotypes by study: Nikopaschou A-375 reconstitutes *ERAP1* allotype 10 versus allotype 2 in an *ERAP1*-KO background;<sup>41</sup> Sanz-Bravo PF97387 is naturally *ERAP2*-deficient (*ERAP1* Hap2/Hap3) and transduced with the ERAP2 392K variant;<sup>29</sup> Sanz-Bravo HLA-B\*27:05 lines are *ERAP2*-positive and homozygous for *ERAP1* Hap2 (6370), Hap3 (LG2), Hap8 (C1R05), or Hap10 (P50);<sup>42</sup> GM19397 (*ERAP2−*, rs2248374 haplotype B homozygous) and GM19452 (*ERAP2+*) are both *ERAP1* Hap2/Hap2;<sup>10;29</sup> originating deposits for the Birdshot LCL, 721.221–HLA-B\*51:01, and HAP1 cohorts did not report *ERAP1* allotypes or *ERAP2* rs2549782 genotypes. Abbreviations: APPM, antigen processing and presentation machinery; DIA, data-independent acquisition; EBV-LCL, Epstein–Barr virus-transformed lymphoblastoid cell line; FDR, false discovery rate; IFN-γ, interferon-γ; IP, immunoprecipitation; KO, knockout; L/H, light over heavy; PSM, peptide-spectrum match; SILAC, stable isotope labeling by amino acids in cell culture; UNT, untreated; WT, wild type.

### 2.2 Public immunopeptidome datasets and identification thresholds

We analyzed released peptide identification and quantification tables at each originating study’s verified false discovery rate (FDR) threshold without re-searching raw spectra, restricting ligands to canonical peptides of 8 to 14 standard amino acids (Table 1). In the Venema Birdshot SILAC panel, ^30^ wild-type (heavy ^13^C_9_,^15^ N Phe/Tyr) and CRISPR *ERAP2*-knockout (light) cells were mixed before lysis and subjected to serial DK1G8 (anti-HLA-A29) and W6/32 (pan-HLA) immunoprecipitations (Proteome Discoverer 2.1 / Mascot Percolator, 1% peptide FDR). Because the heavy channel labeled phenylalanine and tyrosine, only peptides containing at least one Phe or Tyr yield a SILAC ratio; in the mono-allelic reference atlas, 95.6% of HLA-A*29:02 ligands carry Phe or Tyr (90.8% at the C-terminal PΩ anchor) compared with 63.7% across the six Birdshot donor alleles and 60.0% across all 92 reference alleles (Table S1). We retained high-confidence Phe/Tyr-labeled peptide groups with positive finite light-over-heavy ratios and positive grouped wild-type abundance, verifying that filtering for positive wild-type abundance before versus after deduplication of repeated peptide sequences yielded zero differing peptides across all four captures (Table S8). Because conditioning on positive wild-type (heavy) abundance excludes heavy-missing ceiling entries (100), primary ordinary least squares (OLS) retains only light-missing floor entries (0.01, entering at log_2_(0.01) = −6.644; *n* = 117 and 166 in DK1G8, 619 and 961 in W6/32). We therefore also fitted left-censored Tobit models on the primary sets, two-limit Tobit models retaining both floor and ceiling entries without the baseline wild-type abundance covariate, and both-channel OLS models restricted strictly to peptides detected in both heavy and light channels (Table S8).

MaxQuant/Andromeda label-free data-dependent acquisition datasets (Guasp HLA-B*51:01, Sanz-Bravo HLA-B*27:05, PF97387, and GM donor pair) were processed at 5% peptide-spectrum match (PSM) FDR and 1% site FDR with reverse hits and contaminants removed; FragPipe v22 DIA datasets (Nikopaschou A-375 and Shapiro HAP1) were filtered at 1% PSM/peptide FDR (plus DIA-NN *Q* ≤ 0.01 in HAP1). Label-free arms required replicate-completeness filtering across preparations (evaluated by completeness-adjusted refits in Table S2), and the Shapiro HAP1 cohort was acquired across separate acquisition-date batches. For the independent out-of-sample Aranha HAP1 validation (PRIDE PXD085470), ^38^ we processed PEAKS peptide spectral counts across all twelve runs (wild-type and *ERAP1*-knockout, basal and IFN-*γ*, three biological replicates each).

We normalized each run by the summed counts of 2,471 peptides detected across all twelve runs, rescaled to the median run total, and averaged replicates for peptides present in at least two runs per arm within each condition (5,060 basal and 11,861 IFN-*γ* peptides, with 4,704 and 11,050 assigned to HLA-A*02:01, HLA-B*40:01, or HLA-C*03:04). All analyses ran in Python 3.10 with statsmodels 0.14, SciPy, and the MHCflurry 2.2.0 presentation predictor and bundled mono-allelic reference release. ^32^

### 2.3 Published enzymology weight vectors

Per-residue N-terminal cleavage weights *w*(*a*) ∈ [0, 1] were transcribed from published in vitro assays of single recombinant reference allotypes prior to MS modeling. Rather than a probability of cleavage, each continuous weight is a relative in vitro cutting speed normalized to the enzyme’s fastest-cleaved N-terminal amino acid (so 1.0 denotes cleavage at maximum speed and 0.15 denotes 15% of maximum speed). For ERAP1, continuous weights 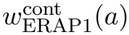 represent initial cleavage rates of N-terminal residue *X* from the intact 9-mer peptide *X*-SIINFEKL normalized to leucine ^22^ across sixteen directly assayed residues (34-fold range from leucine 1.000 to aspartate 0.029), supplemented with four literature-derived substitutions: alanine (0.500) and phenylalanine (0.500) from matched peptide ratios, ^23^ and cysteine (0.750) and glutamine (0.160) from cell-surface presentation assays ^22^ (20.8% of reference P1 positions and 34.1% of total ERAP1 weight mass). For ERAP2, continuous weights 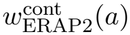 derive from sub-*K*_*M*_ hydrolysis rates on single-residue fluorogenic coumarin substrates (*X*-ACC) normalized to arginine. ^24^ That vector yields seven above-floor residues (six distinct positive rates, with histidine and glutamine tied at 0.015: arginine 1.000, lysine 0.156, methionine 0.064, leucine 0.028, histidine 0.015, glutamine 0.015, and tyrosine 0.012) plus twelve assayed residues and unassayed cysteine placed at the 0.005 assay floor.

Because different studies discretize ERAP2 preferences in different ways, we also evaluated three coarser ERAP2 encodings alongside 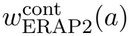: a three-class fluorogenic grouping 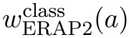 assigning high cleavage to basic residues (R, K = 1.0), intermediate cleavage to M, L = 0.5, and 0.0 to the remaining sixteen residues; a binary basic-residue indicator {R, K}; and Sanz-Bravo’s cellular ERAP2-susceptible set {A, K, M, R, Q}.^29^ For *ERAP1* /*ERAP2* double-knockout comparisons, primary fits used the residue-wise maximum 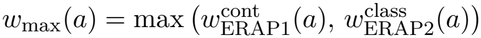, capturing sensitivity to either enzyme. To test whether ERAP1 and ERAP2 act additively or synergistically in cells, ^18;19^ we additionally fitted a normalized additive sum 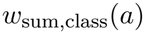 (the sum 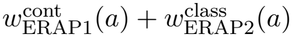 rescaled to [0, 1]) and multiplicative products emphasizing residues targeted by both enzymes 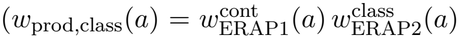 and its continuous counterpart *w*_prod,cont_(*a*)). We also fitted joint two-vector regressions including ERAP1 and ERAP2 weights simultaneously, alongside the 2 × 2 factorial interaction contrast Δ_int,*p*_ = log_2_(*A*_DKO,*p*_*/A*_WT,*p*_) − log_2_(*A*_E1KO,*p*_*/A*_WT,*p*_) − log_2_(*A*_E2KO,*p*_*/A*_WT,*p*_) across ligands quantified in all four arms of 721.221–HLA-B*51:01 to test whether double-knockout remodeling deviates from the sum of the two single knockouts (Table S10).

### 2.4 Reference repertoire metrics

Generalizing earlier P1 comparisons across HLA-B*27 subtypes, ^45^ we computed three baseline features for each allele *h* across its 8–14-mer mono-allelic reference repertoire *L*_*h*_: mean N-terminal susceptibility 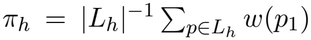 (evaluated using each enzyme’s weight vector), length exposure *λ*_*h*_ (fraction with |*p*| ≥ 10, reflecting ERAP1’s molecular ruler ^17^ ), and precursor self-sufficiency *ρ*_*h*_ (fraction of uniquely mapped human ligands whose +1 N-terminally extended precursor *u*(*p*) · *p*, where *u*(*p*) is the immediate upstream flanking residue in the human proteome, achieves MHCflurry 2.2.0 presentation rank ≤ 2.0%). Standardizing each feature across the 92 alleles by median and Hyndman–Fan type-6 (Weibull) interquartile range defines the enzyme-specific composite score 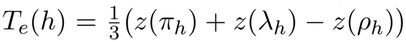 (written *T* (*h*) when enzyme *e* is clear from context, and *T*_ERAP2_(*h*) for ERAP2). Because ERAP2 processes ≤ 9-mer substrates efficiently without ERAP1’s C-terminal ruler, ^17;18^ we also evaluated 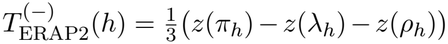, the two-feature score 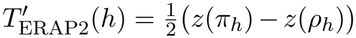 omitting *λ*_*h*_, and continuous-weight equivalents (Table S5). Sampling stability was assessed across 500 within-allele bootstraps and 100 depth-matched resamples at the minimum repertoire size of 687 ligands (Table S7).

### 2.5 Ligand-level linear models, design information, and submotif decomposition

For each retained quantifiable peptide (HLA ligand) *p* (with N-terminal P1 residue *p*_1_, length |*p*|, and quantified MS abundances *A*_low,*p*_ and *A*_high,*p*_ in the lower- and higher-enzyme-activity arms; full symbol glossary in Table S12), we define the per-ligand outcome as the log_2_ relative-abundance ratio *y*_*p*_ = log_2_(*A*_low,*p*_*/A*_high,*p*_), so positive values denote higher relative abundance when enzyme activity is reduced or lost. Because ERAP enzymes can both destroy mature peptide *p* by cleaving its P1 residue and generate *p* by trimming one extra upstream residue *u*(*p*) off its +1 precursor *u*(*p*) · *p*, each peptide *p* is represented by four features (plus donor-allele indicators in deconvolved multi-allelic captures): (1) its published in vitro N-terminal cleavage weight *D*_*p*_ = *w*(*p*_1_), capturing vulnerability of mature *p* to trimming; (2) an operational precursor-generation proxy *G*_*p*_ capturing whether *p* required N-terminal trimming to bind HLA, defined primarily as the binary indicator of poor +1 precursor presentation *G*_*p*_ = I(rank_*h*_(*u*(*p*) · *p*) > 2.0% ∧ |*p*| ≥ 9), where rank_*h*_(·) is the MHCflurry 2.2.0 presentation percentile rank for allele *h* (*G*_*p*_ = 1 flags peptides whose +1 precursor binds HLA poorly on its own—worse than the top 2%—so losing ERAP would deplete such peptides and yield *β*_*G*_ < 0 if precursor generation dominated; restricted to mature lengths ≥ 9 so the +1 precursor is at least a 10-mer; in 721.221–HLA-B*51:01 and Sanz-Bravo B*27, peptides lacking a unique human-proteome +1 flank defaulted to non-binding, rank 100, which we checked by refitting strictly on uniquely mapped flanks), or alternatively the continuous upstream cleavage weight 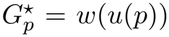 across uniquely mapped +1 flanks; (3) peptide length len_*p*_ = |*p*|; and (4) reference-arm (wild-type or high-activity) baseline abundance log_10_ *A*_*p*_, where *A*_*p*_ = *A*_high,*p*_, controlling for baseline detection level. We then estimate the conditional linear model by OLS with heteroskedasticity-robust (HC1) standard errors:

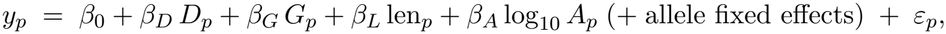

where *β*_*D*_ is the terminal-residue score slope of primary interest and *β*_*G*_ (denoted 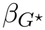 when 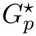 replaces *G*_*p*_) is the precursor-proxy slope. By the Frisch–Waugh–Lovell theorem, 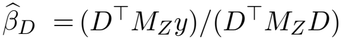, where *M*_*Z*_ = *I* − *Z*(*Z*^⊤^*Z*)^−1^*Z*^⊤^ projects out covariates *Z*, so the denominator *D*^⊤^*M*_*Z*_*D* directly measures how much P1 cleavage variation remains after adjusting for covariates.

We therefore report residualized design information *D*^⊤^*M*_*Z*_*D*, incremental 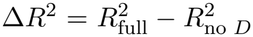, and partial 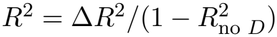 across all contrasts (Tables S2, S9, and S10).

In the Aranha HAP1 validation, we tested basal versus IFN-*γ* slope invariance using a stacked two-condition OLS model with full condition interactions and standard errors clustered by peptide sequence (*n* = 15,754 rows across 11,949 peptide clusters pooled; Table S9). In 721.221–HLA-B*51:01, we stratified regressions across P2 anchor submotifs (Pro2, Ala2, and Other) and applied symmetric Kitagawa–Oaxaca decomposition to intensity-weighted mean *D* between knockout (KO) and wild-type (WT) arms:

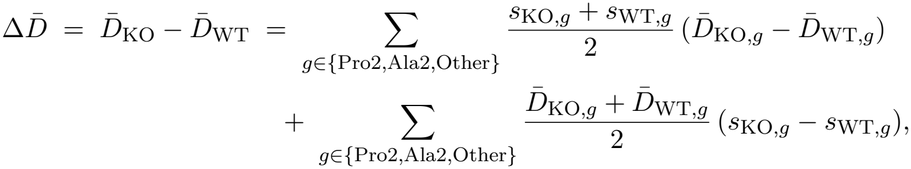

where *s*_KO,*g*_ and *s*_WT,*g*_ denote submotif *g*’s intensity share and 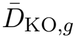 and 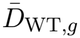 denote its intensity-weighted mean *D*, separating within-submotif trimming from compositional redistribution (Table S10). Additional sensitivity checks omitted log_10_ *A*_*p*_ and allele fixed effects one at a time in A-375 (omitting baseline abundance while keeping allele fixed effects: +1.020; omitting allele fixed effects while keeping abundance: +0.702; omitting both: +0.838) and PF97387 (+0.187, +0.211, and +0.161; Table S8). We also tested models adjusted for per-peptide detection frequency across replicates (completeness adjustment), excluded 403 of 19,110 Shapiro HAP1 peptides detected in *β*_2_-microglobulin (B2M) knockout controls (*β*_*D*_ = +0.439, SE = 0.097, *n* = 6,201), required DIA detection across at least two distinct biological preparations rather than technical injections, and masked homopolymer- or repeat-enriched low-complexity sequences.

### 2.6 Residue-weight permutation testing, deconvolution, and repertoire spanning

Because thousands of peptides share only twenty N-terminal amino-acid weights, standard peptide-level *p* values can overstate support for a biochemical ranking. To test whether the published enzyme ordering outperforms arbitrary amino-acid labelings conditional on the observed dataset, each specificity vector was benchmarked against 1,000 deterministic random permutations of the twenty amino-acid weights (unified per-fit seed across all contrasts) rather than biological replicate exchangeability. Permutations were scored simultaneously as raw *β*_*D*_, HC1 *t* = *β*_*D*_*/*SE(*β*_*D*_), and standardized *β*_*D*_ · sd(*D*). Because thirteen residues share the 0.005 assay floor in the continuous ERAP2 vector, permutations assigning high weights to rare P1 residues yield wide raw-slope null dispersion; we therefore report raw *β*_*D*_ permutation probabilities alongside scale-free *t* and standardized *β*_*D*_ · sd(*D*) probabilities, relying on the scale-free statistics when comparing across heterogeneous P1 distributions. Both right-tail probabilities (*k*_right_ + 1)*/*(1,000 + 1) and two-sided |stat| probabilities (*k*_two_ + 1)*/*(1,000 + 1) are tabulated explicitly (Table 2; Tables S2 and S9). The spread ratio—an outcome-blind measure of P1 weight dispersion that depends only on repertoire amino-acid frequencies—equals observed sd(*D*) divided by median permuted sd(*D*). To test finer ordering within amino-acid classes and calibrate technical run-to-run variation, we additionally ran 1,000 permutations restricted within four physicochemical classes (basic {R, K, H}, acidic {D, E}, polar {S, T, N, Q, C, G, P}, and hydrophobic {A, V, I, L, M, F, Y, W}), fitted binary {R, K}-adjusted ERAP2 models, and computed all 69 pairwise within-genotype biological replicate splits across the 23 multi-replicate label-free, DIA, and spectral-count arms (Table S11).

**Table 2:** Residue-weight permutation probabilities across captures, encodings, and test statistics.

| System and capture | Contrast | Encoding | *n* | Δ*R*<sup>2</sup> (%)<sup>a</sup> | *p*: *β<sub>D</sub>*<sup>b</sup> | *p*: *t*<sup>b</sup> | *p*: *β<sub>D</sub>*sd(*D*)<sup>b</sup> | SR<sup>c</sup> |
|---|---|---|---|---|---|---|---|---|
| Birdshot LCL, A29 IP, rep. 1 | ERAP2 KO | three-class | 2,087 | 1.64 | 0.063 | 0.055 | 0.044 | 1.13 |
| Birdshot LCL, A29 IP, rep. 1 | ERAP2 KO | continuous | 2,087 | 2.13 | 0.004 | 0.005 | 0.004 | 1.31 |
| Birdshot LCL, A29 IP, rep. 2 | ERAP2 KO | three-class | 1,863 | 0.53 | 0.158 | 0.176 | 0.140 | 1.04 |
| Birdshot LCL, A29 IP, rep. 2 | ERAP2 KO | continuous | 1,863 | 1.17 | 0.009 | 0.055 | 0.034 | 1.14 |
| Birdshot LCL, A29 FE, rep. 1 | ERAP2 KO | continuous | 1,688 | — | 0.034 | 0.054 | 0.003 | 1.30 |
| Birdshot LCL, A29 FE, rep. 2 | ERAP2 KO | continuous | 1,482 | — | 0.031 | 0.165 | 0.027 | 1.18 |
| Birdshot LCL, A*29:02 only, rep. 1 | ERAP2 KO | continuous | 1,329 | — | 0.029 | 0.096 | 0.060 | 0.87 |
| Birdshot LCL, A*29:02 only, rep. 2 | ERAP2 KO | continuous | 1,193 | — | 0.040 | 0.265 | 0.119 | 0.70 |
| Birdshot LCL, W6/32 IP, rep. 1 | ERAP2 KO | three-class | 8,011 | 5.07 | 0.009 | 0.005 | 0.006 | 1.36 |
| Birdshot LCL, W6/32 IP, rep. 1 | ERAP2 KO | continuous | 8,011 | 3.56 | 0.035 | 0.002 | 0.003 | 1.64 |
| Birdshot LCL, W6/32 IP, rep. 2 | ERAP2 KO | three-class | 8,195 | 4.22 | 0.016 | 0.007 | 0.008 | 1.37 |
| Birdshot LCL, W6/32 IP, rep. 2 | ERAP2 KO | continuous | 8,195 | 2.74 | 0.053 | 0.012 | 0.012 | 1.64 |
| Birdshot LCL, W6/32 FE, rep. 1 | ERAP2 KO | continuous | 6,261 | — | 0.029 | 0.001 | 0.001 | 1.96 |
| Birdshot LCL, W6/32 FE, rep. 2 | ERAP2 KO | continuous | 6,393 | — | 0.032 | 0.007 | 0.007 | 1.98 |
| Birdshot LCL, A29 IP, rep. 1 | ERAP2 KO | ERAP1 cont. | 2,087 | — | 0.933 | 0.915 | 0.933 | 0.97 |
| 721.221–B*51:01 | ERAP2 KO | three-class | 1,382 | 0.15 | 0.170 | 0.223 | 0.210 | 0.80 |
| 721.221–B*51:01 | ERAP2 KO | continuous | 1,382 | 0.01 | 0.300 | 0.422 | 0.481 | 0.38 |
| 721.221–B*51:01 | ERAP1 KO | continuous | 1,317 | 0.68 | 0.755 | 0.907 | 0.922 | 1.51 |
| 721.221–B*51:01 | double KO, c1 | max | 1,085 | 0.40 | 0.888 | 0.925 | 0.920 | 1.17 |
| 721.221–B*51:01 | double KO, c19 | max | 1,138 | 0.97 | 0.935 | 0.968 | 0.963 | 1.16 |
| A-375, eligible, allele FE | ERAP1 allotype | continuous | 1,494 | 1.73 | 0.049 | 0.142 | 0.118 | 0.77 |
| HAP1 (Shapiro), allele FE | ERAP1 KO | continuous | 6,260 | 0.24 | 0.070 | 0.144 | 0.141 | 0.90 |
| HAP1 (Shapiro), HLA-B*40:01 | ERAP1 KO | continuous | 3,451 | — | 0.013 | 0.087 | 0.086 | 0.82 |
| HAP1 (Aranha basal), allele FE | ERAP1 KO | continuous | 4,704 | 0.32 | 0.195 | 0.223 | 0.214 | 0.99 |
| HAP1 (Aranha IFN-*γ*), allele FE | ERAP1 KO | continuous | 11,050 | 0.47 | 0.167 | 0.176 | 0.172 | 0.98 |
| PF97387, eligible, allele FE | ERAP2 gain | three-class | 2,911 | 0.29 | 0.096 | 0.086 | 0.086 | 0.97 |
| PF97387, eligible, allele FE | ERAP2 gain | continuous | 2,911 | — | 0.089 | 0.054 | 0.070 | 0.97 |
| Sanz-Bravo B*27, Hap10 vs. Hap2 | ERAP1 haplotype | continuous | 4,343 | 0.12 | 0.654 | 0.615 | 0.630 | 0.84 |
| GM19397 vs. GM19452 | ERAP2−/+ | three-class | 1,163 | 2.70 | 0.990 | 0.991 | 0.998 | 0.93 |
| 721.221–B*51:01, c1 vs. c19 | clone control | max | 1,406 | 2.25 | 0.031 | 0.019 | 0.026 | 1.13 |

<sup>a</sup>Δ*R*<sup>2</sup> denotes incremental variance explained by adding *D* to the covariate model (dashes indicate subset, fixed-effect, or sensitivity rows whose model *R*<sup>2</sup> values are tabulated in Tables S2 and S6). <sup>b</sup>Right-tail probabilities over 1,000 residue-weight permutations scored on identical draws as raw *β<sub>D</sub>*, HC1 *t* = *β<sub>D</sub>*/SE(*β<sub>D</sub>*), and standardized *β<sub>D</sub>*sd(*D*); two-sided |*β<sub>D</sub>*| permutation *p* values are tabulated in Tables S2 and S9 (for example, clone 1 vs. clone 19 two-sided *p* = 0.064; P50 batch two-sided *p* = 0.733). <sup>c</sup>SR denotes spread ratio (observed sd(*D*) divided by median permuted sd(*D*)). Abbreviations: FE, allele fixed effects; IFN-*γ*, interferon-*γ*; IP, immunoprecipitation; KO, knockout; LCL, lymphoblastoid cell line.

Because pan-HLA captures from natural cell lines mix peptides presented by up to six co-expressed HLA class I alleles, we assigned each multi-allelic peptide to the strongest MHCflurry 2.2.0 donor allele only when its lowest percentile rank *r*_1_ ≤ 2.0% and second-lowest (runner-up) rank *r*_2_ ≥ 2*r*_1_ (strong binding to one allele and at least a twofold rank margin over every competing allele). Assignment precision and recall were benchmarked across 100 hidden-label resamples of mono-allelic reference pools under equal and sample-matched mixtures, retaining benchmark-eligible alleles achieving ≥ 0.50 precision and recall. Within pan-HLA captures retaining *m* = 3 or 4 eligible alleles (≥ 60 ligands each), *T*_*e*_(*h*) was tested against median |*y*_*p*_| and *β*_*D,h*_ across all *m*! allele orderings. Finally, to test whether known disease-associated HLA–ERAP pairs simply carry higher bulk proportions of ERAP-cleavable N-termini than comparator pairs, favorable-residue spanning *S*(*h, e*) (the fraction of allele *h*’s mono-allelic reference ligands starting with a favorable P1 residue: {R, K} for ERAP2; {L, M, F, A, I, Y, C} for ERAP1) and its within-enzyme percentile *P*_*S*_(*h, e*) were compared across four reported MHC-I-opathy pairs ^3–5;12^ and three unreported or published-null pairs ^31;46^ by exact permutation across all 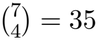 labelings, with sensitivity checks using continuous mean *π*_*h*_, measured-only ERAP1 residues, and an eight-pair set adding abacavir-associated HLA-B*57:01 × ERAP1^9^ 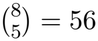labelings; Table S7).

## 3 Results

### 3.1 Continuous in vitro ERAP2 cleavage rates track ligand remodeling on HLA-A29 captures from a birdshot-associated donor

We first asked how closely purified ERAP2 cleavage scales measured in vitro align with relative HLA class I ligand shifts when *ERAP2* is deleted in cells from a birdshot chorioretinopathy-associated donor carrying HLA-A*29:02, evaluating serial anti-HLA-A29 (DK1G8) and pan-HLA (W6/32) SILAC captures alongside censoring, allele-deconvolution, and cross-enzyme checks. Across 2,087 and 1,863 quantified Phe/Tyr-labeled peptides in two replicates of the anti-HLA-A29 (DK1G8) SILAC capture from the Venema Birdshot panel,^30^ continuous fluorogenic ERAP2 cleavage weights yielded positive terminal-residue score slopes (*β*_*D*_ = +1.165, SE = 0.149, right-tail permutation *p* = 0.004 in Replicate 1; *β*_*D*_ = +1.202, SE = 0.250, *p* = 0.009 in Replicate 2; Table 2; Tables S2 and S6). Adding *D* accounted for incremental variance Δ*R*^2^ = 2.1% and 1.2% (partial *R*^2^ = 2.2% and 1.2%) within full-model *R*^2^ values of 4.2% and 5.8% (Table S3). Continuous ERAP2 weights separated clearly from random amino-acid rankings in both replicates (Figure 2A,B; Table 2), whereas the three-class grouping did not separate from random residue rankings on the raw-slope statistic (*p* = 0.063 and *p* = 0.158; Table 2).

**Figure 2:**
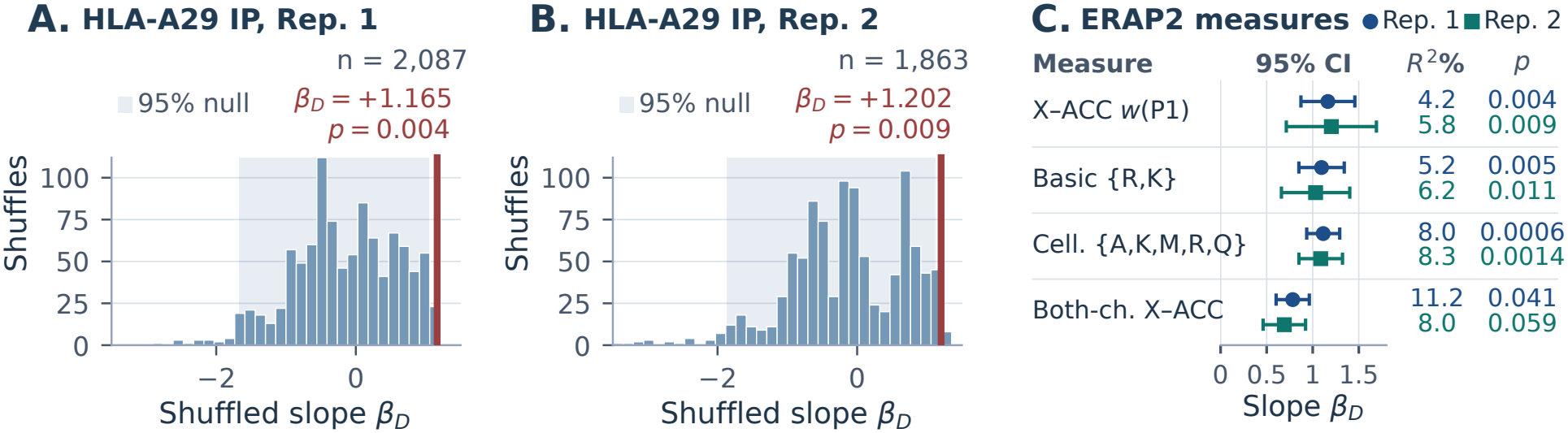
Continuous ERAP2 permutation nulls and cellular versus fluorogenic specificity on the anti-HLA-A29 SILAC knockout capture. **A**,**B**. Empirical distributions of the terminal-residue score slope *β*_*D*_ on continuous purified fluorogenic *X*-ACC rates *w*(P1) across 1,000 random permutations of the twenty amino acid weights in the DK1G8 anti-HLA-A29 immunoprecipitation for Replicate 1 (*n* = 2,087, *β*_*D*_ = +1.165, SE = 0.149, right-tail *p* = 0.004; **A**) and Replicate 2 (*n* = 1,863, *β*_*D*_ = +1.202, SE = 0.250, right-tail *p* = 0.009; **B**). Vertical red lines mark observed *β*_*D*_ and shaded blue regions span the central 95% (2.5th to 97.5th percentiles) of permuted slopes. **C**. Plotted point estimates and robust 95% confidence intervals (1.96 × SE), full-model in-sample *R*^2^ (%), and right-tail permutation *p* values across Replicates 1 (circles) and 2 (squares) comparing continuous fluorogenic *X*-ACC rates *w*(P1) (full *R*^2^ = 4.2% and 5.8%, incremental Δ*R*^2^ = 2.1% and 1.2%; three-class *p* = 0.063 and 0.158 in Table 2), basic residues {R, K} (full *R*^2^ = 5.2% and 6.2%, exact two-residue permutation *p* = 1*/*190 = 0.005 and 2*/*190 = 0.011 across all 190 pairs), Sanz-Bravo’s published ERAP2-susceptible set {A, K, M, R, Q}^29^ (*β*_*D*_ = +1.114 and +1.087; full *R*^2^ = 8.0% and 8.3%; exact five-residue permutation *p* = 0.00058 and 0.00135 across 15,504 subsets), and continuous *X*-ACC rates restricted to peptides quantified in both heavy and light SILAC channels (*n* = 1,970, *β*_*D*_ ± SE = +0.783 ± 0.092, *p* = 0.041, standardized permutation *p* = 0.005; *n* = 1,697, +0.692 ± 0.118, *p* = 0.059). ERAP, endoplasmic reticulum aminopeptidase; HLA, human leukocyte antigen; IP, immunoprecipitation.

Because SILAC floor and ceiling ratios can influence linear slopes, we tested sensitivity to censoring assumptions across all four Birdshot captures (Table S8). Left-censored Tobit fits on the 117 and 166 floor-censored DK1G8 ligands gave *β*_*D*_ = +1.196 and +1.269, closely matching primary OLS, while two-limit Tobit models retaining both floor and heavy-missing ceiling entries without the baseline wild-type abundance covariate (undefined for heavy-missing entries) yielded +1.638 and +1.387 (Table S8). Restricting strictly to peptides quantified in both SILAC channels attenuated slope magnitudes by 33% and 42% (+0.783 and +0.692) while increasing incremental variance explained (Δ*R*^2^ = 3.0% and 1.5%; Figure 2C; Tables S6 and S8).

When we assigned peptides from the anti-HLA-A29 capture (14.1% and 10.7% basic R/K overall) to benchmark-eligible donor alleles with allele fixed effects (*n* = 1,688 and 1,482), the continuous ERAP2 slopes stayed positive (*p* = 0.034 and *p* = 0.031; Table 2; Table S6). Restricting strictly to ligands we assigned to HLA-A*29:02 (*n* = 1,329 and 1,193; 5.3% and 3.9% R/K) also gave positive slopes (+1.602 and +1.542, *p* = 0.029 and *p* = 0.040). However, scale-free permutation support (HC1 *t* and standardized *β*_*D*_sd(*D*) tests; Table 2) weakened in this subset because arginine (*w* = 1.000) accounts for fewer than 3% of P1 residues on HLA-A*29:02. As a negative cross-enzyme control, we scored this same *ERAP2* knockout with continuous ERAP1 weights and observed a negative slope near the bottom of the permutation null in Replicate 1 (*p* = 0.933; Table 2).

Sequential pan-HLA class I (W6/32) captures from the A29-depleted SILAC lysates confirmed ERAP2 trimming at fourfold higher depth (8,011 and 8,195 ligands; Table 2). Because co-expressed HLA-A*03:01 prefers positively charged N-termini (48.1% R/K in Replicate 1), basic residues rose to 21.4% of all W6/32 ligands compared with 14.1% in DK1G8 Replicate 1 (Table S6). On whole W6/32 captures, three-class weights exceeded random residue permutations on all statistics (Δ*R*^2^ = 5.07% and 4.22%, raw-slope *p* = 0.009 and *p* = 0.016), while continuous weights yielded Δ*R*^2^ = 3.56% and 2.74% (raw-slope *p* = 0.035 and *p* = 0.053) and separated from random permutations on the scale-free *t* and standardized *β*_*D*_sd(*D*) benchmarks in both replicates (Table 2). Our left-censored Tobit estimates (+1.369 and +1.406) closely tracked primary OLS (+1.318 and +1.314; Table S8). Continuous weights also stayed positive after allele assignment with donor HLA fixed effects (*n* = 6,261 and 6,393, *p* = 0.029 and *p* = 0.032; Table 2). High basic-residue prevalence nearly doubled the spread of continuous cleavage weights relative to random shuffles (spread ratio 1.64 whole and 1.96–1.98 among allele-assigned ligands; 2.70 on HLA-A*03:01; Table 2), so the same enzyme preference produces a far larger standardized effect (*β*_*D*_sd(*D*)) and Δ*R*^2^ on a basic-rich repertoire than on a basic-poor one.

### 3.2 Alanine-initiated ligands accumulate on HLA-A*29:02 although alanine sits at the fluorogenic assay floor

We next asked which individual N-terminal amino acids accumulate or drop most strongly when *ERAP2* is deleted, and how single-residue fluorogenic assays diverge from cellular peptide remodeling. Building on Venema et al. ^30^, who first documented basic-residue and alanine remodeling in this knockout line, we found that two residues behave differently in cells than the purified assay predicts.

Across the twenty standard N-termini on anti-HLA-A29, we found that mean log_2_(KO*/*WT) shifts reproduced closely between replicates (*ρ* = 0.91; Figure 3B; Table S1), led in both replicates by arginine (+0.97 in Replicate 1, +0.62 in Replicate 2) and alanine (+0.76 and +0.59; and across both-channel peptides, Table S6). Leucine (−0.99 and −1.25), proline, and tryptophan (−1.60 and −1.98) sank to rank seventeen or lower (Figure 3A), while replicate medians confirmed alanine, arginine, and lysine at the top while narrowing the arginine-to-tryptophan span (Table S1).

**Figure 3:**
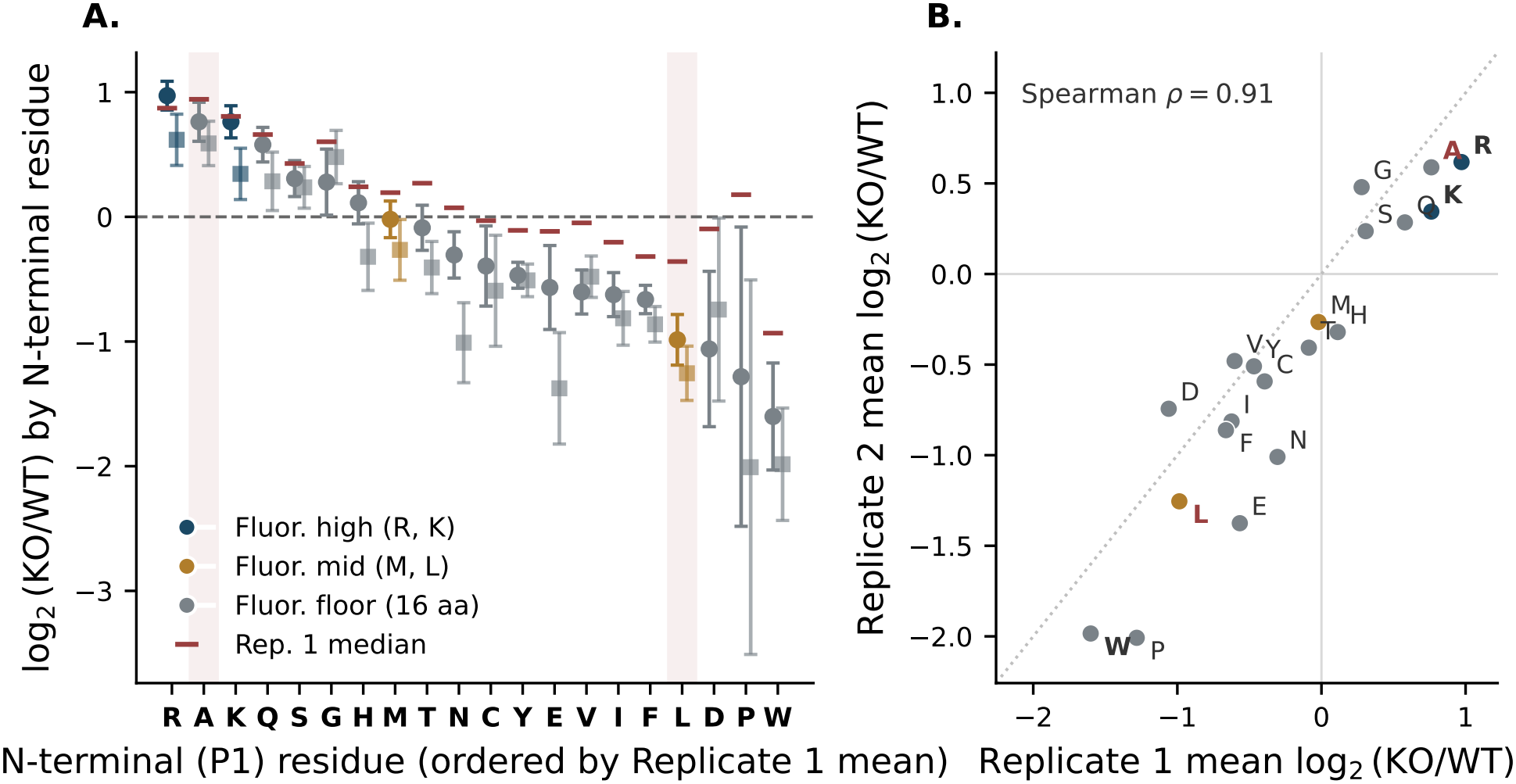
Model-free N-terminal abundance shifts reproduce across biological replicates and contrast fluorogenic *X*-ACC classification with cellular alanine enrichment. Per-residue log_2_(KO*/*WT) in the DK1G8 anti-HLA-A29 SILAC captures (*n* = 2,087 in Replicate 1; *n* = 1,863 in Replicate 2; exact counts and values in Table S1; Replicate 2 arginine +0.62, alanine +0.59, leucine −1.25, tryptophan −1.98), colored by the three-class discretization of fluorogenic *X*-ACC rates. **A**. Mean ± SEM in Replicate 1 (circles) and Replicate 2 (squares), ordered by Replicate 1 mean, with Replicate 1 medians marked by horizontal red bars. Shaded bands highlight alanine (at the 0.005 *X*-ACC floor, ranked second by mean and first by median in both replicates, +0.94 and +0.93) and leucine (upweighted from 0.028 to 0.5 in three-class scoring, ranked seventeenth in both replicates). **B**. Cross-replicate concordance of per-residue mean log_2_(KO*/*WT) across the twenty standard residues (Spearman *ρ* = 0.91; dotted line denotes identity). KO, knockout; SEM, standard error of the mean; WT, wild type.

Leucine-starting ligands fell sharply while alanine-starting ligands accumulated nearly as strongly as arginine, explaining why three-class discretization underperformed and why cellularly derived residue sets outperformed *X*-ACC rates on the whole DK1G8 capture (Table S6). Adjusting per-residue P1 shifts for precursor proxy *G*_*p*_, peptide length, reference abundance, and donor allele fixed effects (or restricting strictly to HLA-A*29:02-assigned ligands) preserved arginine (+1.06 and +0.89 adjusted whole; +1.46 and +1.14 on HLA-A*29:02), lysine, and alanine (+0.79 and +0.64 adjusted whole; +1.13 and +0.77 on HLA-A*29:02) as the top three enriched N-termini across both replicates while keeping leucine at rank 18 or 19 (−0.98 to −1.31; Table S1). Our three-class thresholding inflated leucine 18-fold from its low continuous rate (0.028) to 0.5, diluting basic-residue enrichment with depleted leucine ligands; scoring binary {R, K} alone improved full-model *R*^2^ (5.2% and 6.2%) over both three-class and continuous *X*-ACC scales (exact two-residue permutation *p* = 1*/*190 = 0.005 and 2*/*190 = 0.011 across all 190 pairs; Figure 2C; Table S6). To test whether continuous *X*-ACC ordering adds information beyond basic residues alone or broad amino-acid chemistry, we controlled for binary {R, K}—which attenuated the residual continuous *X*-ACC slope—and ran permutations restricted within physicochemical classes, which remained supportive on DK1G8 (*p* = 0.031 and *p* = 0.050; Table S11). Conversely, cellular alanine ranked first by median in both replicates despite sitting at the 0.005 floor of fluorogenic coumarin hydrolysis. When we applied Sanz-Bravo’s published peptide-derived ERAP2-susceptible set {A, K, M, R, Q},^29^ it explained the most variance on DK1G8 (*R*^2^ = 8.0% and 8.3%; exact five-residue permutation *p* = 0.00058 and 0.00135 across 15,504 subsets; Figure 2C; Table S6). Two mechanisms can account for these cellular shifts: single-residue *X*-ACC substrates omit P1^′^ and P2^′^ peptide-backbone contacts near the catalytic zinc^28^ and may understate X-Ala bond cleavage, ^29;30^ while ERAP2 removal of N-terminal basic residues from *u*(*p*) ∈ {R, K} precursors generates downstream leucine- and phenylalanine-initiated HLA-A*29:02 ligands that drop when *ERAP2* is deleted. ^1;29^ A direct kinetic benchmark comparing single-residue *X*-ACC substrates against matched peptide backbones across both common ERAP2 rs2549782 (392N and 392K) allotypes ^25^ would distinguish between these two mechanisms.

### 3.3 Lowering ERAP1 or ERAP2 activity enriches cleavable N-termini in five of six single-enzyme perturbations

To test whether restoring an enzyme reverses the remodeling seen after knockout—and whether in vitro cleavage rates track cellular shifts across both enzymes and distinct cell lines—we compared all six single-enzyme isogenic perturbations across five cellular systems (orienting every comparison so positive *β*_*D*_ denotes accumulation of fast-cleaved N-termini at lower enzyme activity; Figure 4A,B; Table S2). In naturally *ERAP2*-deficient PF97387 cells from the Sanz-Bravo rescue panel, ^29^ orienting outcomes as log_2_(mock*/*ERAP2) so lower enzyme activity remains positive yielded three-class ERAP2 *β*_*D*_ = +0.215 (SE = 0.063, *p* = 0.096; continuous ERAP2 *β*_*D*_ = +0.389, SE = 0.079, HC1 *t* permutation *p* = 0.054) across 2,911 deconvolved ligands and +0.201 on HLA-A*29:02-assigned peptides (Figure 4A; Tables S2 and S6). Deleting *ERAP2* and restoring *ERAP2* thus shifted HLA-A*29:02 N-termini in opposite directions, whereas replacing the GFP vector control with untransduced parental cells attenuated the slope to +0.068 (Table S2).

**Figure 4:**
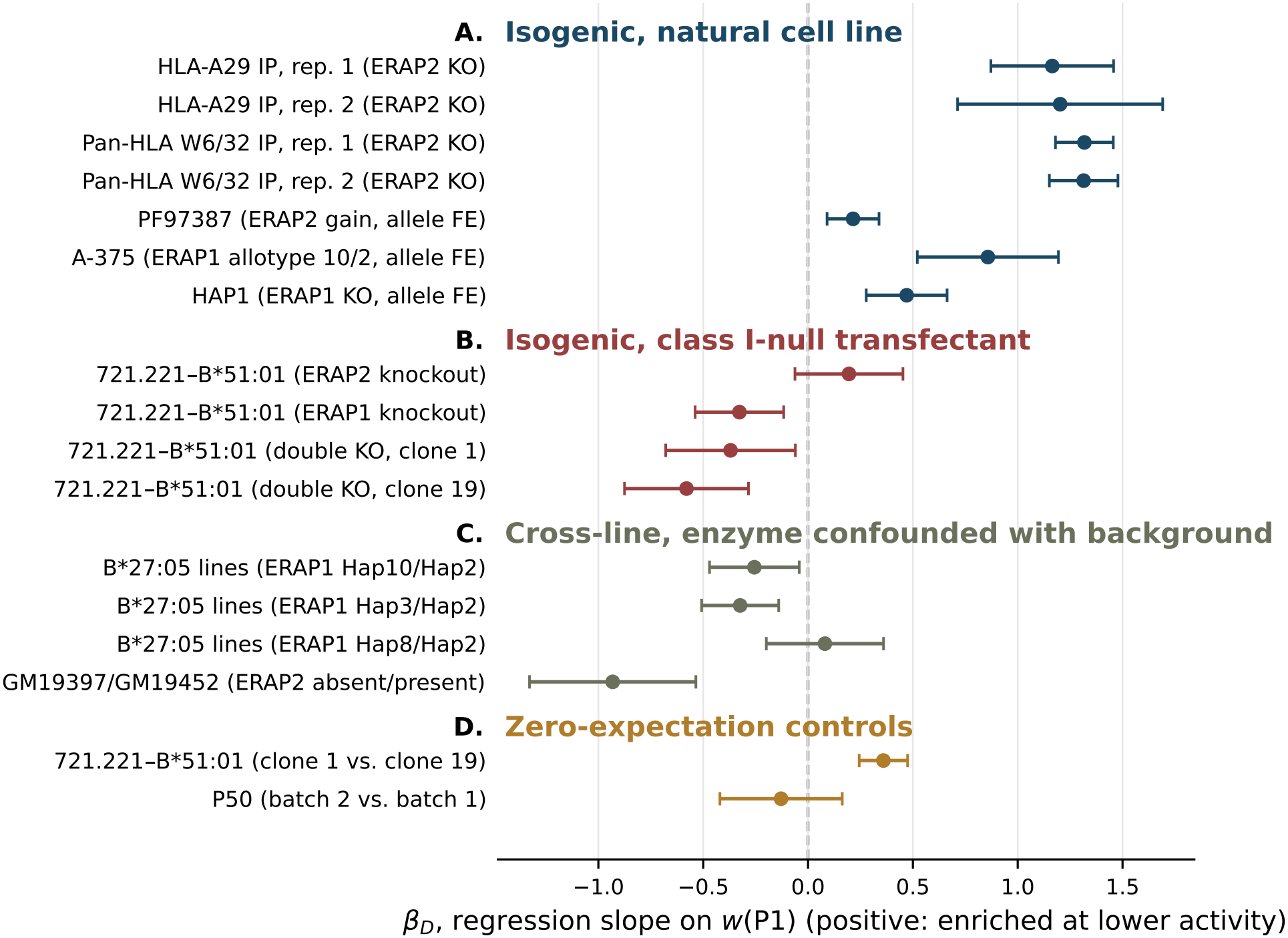
Terminal-residue score slopes agree in sign across five of six single-enzyme isogenic perturbation arms and separate from cross-donor and clonal controls. Point estimates (*β*_*D*_ ±SE) and plotted peptide-level 95% HC1 intervals (1.96 × SE) across seventeen contrasts (the eighteenth compendium contrast, the untransduced PF97387 vector-control check, is reported in Table S2 alongside standardized slopes *β*_*D*_sd(*D*), continuous-ERAP2 refits, and covariate sensitivities), oriented so positive values indicate higher relative ligand abundance at lower enzyme activity. All weight vectors span [0, 1]: SILAC *ERAP2* knockouts display continuous-rate slopes, remaining ERAP2 contrasts show three-class slopes (continuous refits: PF97387 +0.389 ± 0.079, 721.221–B*51:01 +0.210 ± 0.295, GM19397/GM19452 −1.607 ± 0.423), ERAP1 contrasts show continuous ERAP1 slopes, and double knockouts use *w*_max_. **A**. Isogenic perturbations in natural cell lines across serial captures, lentiviral ERAP2 gain, ERAP1 allotype substitution, and *ERAP1* knockout (biological-preparation filters requiring detection across distinct preparations: A-375 allele FE +0.631 ± 0.184, *n* = 1,135; HAP1 +0.530 ± 0.100, *n* = 6,038; *β*_2_-microglobulin [B2M] KO-excluded +0.439 ± 0.097, *n* = 6,201). **B**. Isogenic CRISPR knockouts in the class I-null 721.221–HLA-B*51:01 transfectant. **C**. Cross-donor lymphoblastoid comparisons where enzyme status is confounded with host genetic background. **D**. Zero-expectation controls comparing two independent *ERAP1* /*ERAP2* double-knockout clones (clone 1 vs. clone 19: *β*_*D*_ = +0.359 ± 0.059, right-tail *p* = 0.031, orientation-invariant two-sided *p* = 0.064) and two acquisition batches of cell line P50 (right-tail *p* = 0.571, two-sided *p* = 0.733). FE, allele fixed effects; IP, immunoprecipitation; KO, knockout.

Across the six single-enzyme perturbation arms we fitted, five of six (83%) yielded positive *β*_*D*_ slopes (Figure 4A,B; Table S2): all four natural cell-line perturbations plus *ERAP2* deletion in 721.221–HLA-B*51:01 (three-class *β*_*D*_ = +0.195, SE = 0.131, *n* = 1,382; Table 2; Table S2). Specifically, every natural cell-line perturbation was positive: Birdshot *ERAP2* knockout, PF97387 *ERAP2* rescue, Nikopaschou A-375 melanoma expressing hypoactive ERAP1 allotype 10 versus allotype 2 (*β*_*D*_ = +0.858, SE = 0.172, *n* = 1,494, Δ*R*^2^ = 1.73%, *p* = 0.049),^41^ and Shapiro HAP1 *ERAP1* knockout (*β*_*D*_ = +0.470, SE = 0.098, *n* = 6,260, Δ*R*^2^ = 0.24%, *p* = 0.070; HLA-B*40:01 subset *p* = 0.013; within-class permutation *p* = 0.042 pooled and 0.032 on HLA-B*40:01; Table S11).^35^ Within A-375, per-allele stratification showed strong positive ERAP1 slopes on HLA-B*44:03 (*β*_*D*_ = +1.429 ± 0.275, *n* = 764, *D*^⊤^*M*_*Z*_*D* = 23.7, *p* = 0.030) and HLA-A*02:01 (+1.606 ± 0.418, *n* = 359, *D*^⊤^*M*_*Z*_*D* = 8.5, *p* = 0.005), whereas HLA-A*01:01 (−0.110 ± 0.230, *n* = 239) and abacavir-associated HLA-B*57:01 in these drug-free cells (−0.158 ± 0.531, *n* = 132) carried far less P1 design information than HLA-B*44:03 or HLA-A*02:01 (*D*^⊤^*M*_*Z*_*D* = 2.4 and spread ratio 0.58 on HLA-B*57:01, alongside an upstream +1 cleavage slope 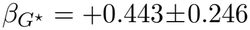 Table S6). Both A-375 and PF97387 slopes were insensitive to whether baseline abundance or allele fixed effects were included (A-375 +0.702 to +1.020; PF97387 +0.161 to +0.215; Table S8). The Shapiro HAP1 *ERAP1* slope also persisted when excluding peptides detected in B2M-knockout controls (*β*_*D*_ = +0.439, *n* = 6,201) and when requiring detection across distinct biological preparations (+0.530, *n* = 6,038; Table S6). Only *ERAP1* deletion in the single-allele transfectant 721.221–HLA-B*51:01^31^ produced a negative pooled slope (*β*_*D*_ = −0.327, SE = 0.108, *n* = 1,317; Figure 4B).

### 3.4 Predefined in vitro ERAP1 cleavage rates reproduce allele-specific trimming rankings (HLA-B*40:01 > HLA-A*02:01 > HLA-C*03:04) in an independent knockout cohort under basal and IFN-*γ* states

We next asked whether predefined in vitro ERAP1 cleavage rates and the upstream 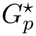 score transfer without retuning to an independent HAP1 *ERAP1*-knockout immunopeptidome profiled under basal (untreated) and IFN-*γ*-stimulated conditions^38^ (Figure 5A; Table S9). In basal cells, these fixed ERAP1 cleavage rates produced a positive pooled slope with allele fixed effects (*β*_*D*_ = +0.235, SE = 0.056, *n* = 4,704, Δ*R*^2^ = 0.32%, *p* = 0.195; all peptides +0.271, *n* = 5,060). Under IFN-*γ* stimulation, which more than doubled quantified repertoire depth, the pooled slope rose to +0.281 (SE = 0.034, *n* = 11,050, Δ*R*^2^ = 0.47%, *p* = 0.167; all peptides +0.314, *n* = 11,861). Across both states, our allele-stratified fits reproduced the same allele ordering observed in the Shapiro HAP1 cohort (HLA-B*40:01 > HLA-A*02:01 > HLA-C*03:04): HLA-B*40:01 led strongly (+0.368 basal, +0.453 IFN-*γ*), followed by HLA-A*02:01 (+0.186 basal, +0.187 IFN-*γ*), and near-zero HLA-C*03:04 (+0.055 basal, +0.090 IFN-*γ*, whereas Shapiro’s HLA-C*03:04 slope was negative at −0.248; Figure 5A; Tables S6 and S9). In peptide-clustered two-condition interaction models, we found that per-allele P1 trimming slopes remained invariant to IFN-*γ* induction (pooled IFN-*γ*-minus-basal slope difference Δ*β*_*D*_ = +0.046, *p* = 0.41; Table S9), while the upstream +1 cleavage slope 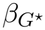 stayed positive in both states (+0.161 basal, +0.248 IFN-*γ*).

**Figure 5:**
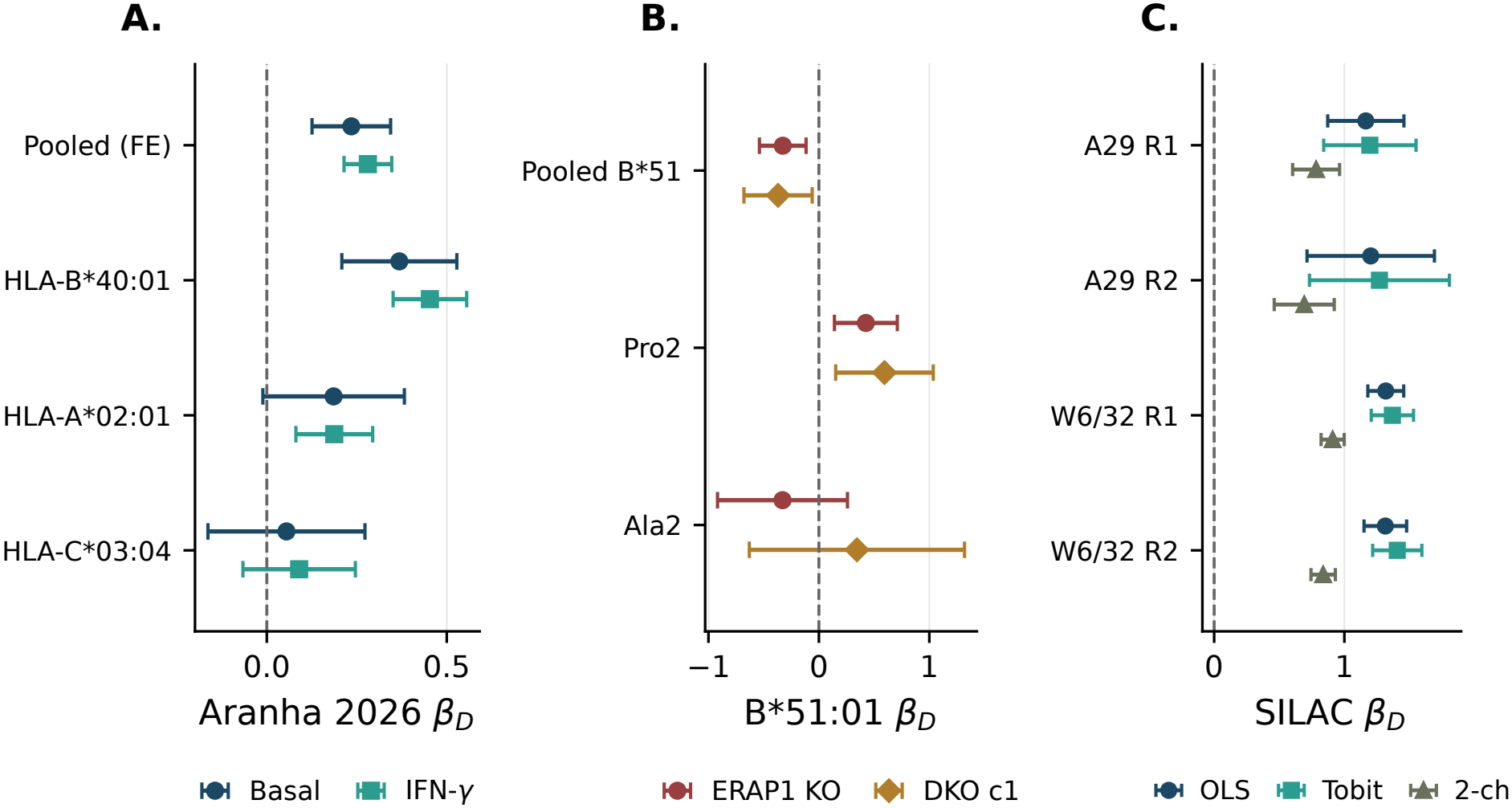
Out-of-sample HAP1 *ERAP1*-knockout validation across basal and IFN-*γ* states, HLA-B*51:01 Pro2/Ala2 submotif resolution, and SILAC Tobit censoring sensitivity. **A**. Independent out-of-sample evaluation of continuous ERAP1 weights in an independent HAP1 *ERAP1*-knockout cohort under basal (blue circles; *n* = 4,704 pooled allele FE) and IFN-*γ*-stimulated (teal squares; *n* = 11,050 pooled allele FE) conditions, ^38^ reproducing the HLA-B*40:01 > HLA-A*02:01 > HLA-C*03:04 ordering with invariant per-allele slopes across cytokine induction (peptide-clustered pooled KO × IFN-*γ* interaction *p* = 0.41; exact values in Table S9). **B**. P2-anchor submotif decomposition of 721.221–HLA-B*51:01 *ERAP1* knockout (red circles) and double-knockout clone 1 (gold diamonds), ^31^ showing Simpson’s paradox: pooled negative slopes (*β*_*D*_ = −0.327 and −0.370) reverse to positive slopes within the dominant Pro2 submotif (+0.425 and +0.594; adding P2-submotif fixed effects alone flips pooled *β*_*D*_ to +0.208 and +0.416), while symmetric Kitagawa–Oaxaca decomposition of repertoire-mean 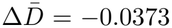 in *ERAP1* KO separates a negative Pro2-to-Ala2 compositional shift (−0.0477, driven by Pro2 share falling from 51.2% to 39.9%) from a positive net within-submotif shift (+0.0104 intensity-weighted; −0.0215 compositional vs. +0.0099 within-submotif in count-weighted means; exact values in Table S10). **C**. Continuous ERAP2 *β*_*D*_ estimates across all four Venema Birdshot SILAC captures comparing primary OLS (blue circles), left-censored Tobit treating 0.01-floor entries as censored (teal squares), and both-channel OLS (gray triangles; exact values including two-limit Tobit in Table S8). Error bars denote 1.96 × SE. DKO, double knockout; FE, allele fixed effects; IFN-*γ*, interferon-*γ*; KO, knockout; OLS, ordinary least squares.

### 3.5 Pro2-to-Ala2 submotif redistribution masks positive within-Pro2 trimming on HLA-B*51:01

Returning to the sole negative single-enzyme slope from our discovery compendium (721.221–HLA-B*51:01 *ERAP1* knockout, *β*_*D*_ = −0.327), we next tested whether it arises from between-submotif redistribution across its Pro2 and Ala2 ligand pools ^31^ rather than reversed within-submotif cleavage (Figure 5B; Table S10). We partitioned the 1,317 quantified ligands into Pro2 (52.2% of quantified sequences, *n* = 687), Ala2 (38.0%, *n* = 500), and noncanonical Other (9.9%, *n* = 130), which exposed Simpson’s paradox. Because Pro2 ligands carry nearly fourfold higher mean P1 ERAP1 susceptibility than Ala2 ligands (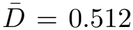versus 0.135) yet decline as a group when *ERAP1* is deleted (mean *y*_*p*_ = −0.611 versus +0.154 on Ala2), between-submotif covariance is strongly negative; simply adding P2-submotif fixed effects to the pooled regression flipped *β*_*D*_ from −0.327 (SE = 0.108) to +0.208 (SE = 0.124), and stratifying within the dominant Pro2 submotif yielded a strongly positive slope (*β*_*D*_ = +0.425, SE = 0.145, Δ*R*^2^ = 1.17%, *D*^⊤^*M*_*Z*_*D* = 93.4). By contrast, Ala2 (−0.330) and Other (−0.516) remained imprecise with five- to tenfold lower design information than Pro2 (Table S10). We saw the same reversal in both double-knockout clones: pooled slopes of −0.370 (clone 1) and −0.580 (clone 19) flipped positive upon adding P2-submotif fixed effects (+0.416 ± 0.189 and +0.483 ± 0.183) and within both Pro2 (+0.594 and +0.593) and Ala2 (+0.344 and +0.659; Figure 5B; Table S10), and this positive within-Pro2 reversal held across additive (*w*_sum,class_: +0.466 and +0.506) and multiplicative (*w*_prod,class_: +0.652 and +0.761) double-knockout encodings (Table S10).

Evaluating the 2 × 2 factorial interaction contrast Δ_int,*p*_ under *w*_max_ across peptides quantified in all four arms (*n* = 948 and 982) gave near-zero interaction slopes within Pro2 (+0.327 ± 0.198 in clone 1; −0.073 ± 0.230 in clone 19), while continuous multiplicative ERAP1×ERAP2 weights (*w*_prod,cont_) collapsed in design information (*D*^⊤^*M*_*Z*_*D* = 0.13–0.24) because only 0.94% (13 of 1,382) of HLA-B*51:01 ligands carry basic P1 residues (Table S10). Separate from the regression slope, symmetric Kitagawa–Oaxaca decomposition of the repertoire-wide mean susceptibility shift 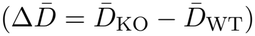 confirmed large compositional redistribution: in *ERAP1* knockout, the total intensity-weighted shift 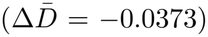 split into a negative Pro2-to-Ala2 compositional term (−0.0477, driven by Pro2’s intensity share dropping from 51.2% in wild type to 39.9% in knockout at midpoint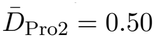, contributing −0.0565) and a positive net within-submotif term (+0.0104, comprising +0.0012 from Pro2, −0.0017 from Ala2, and +0.0109 from Other; in detected-count means, 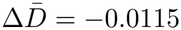 split into −0.0215 compositional and +0.0099 within-submotif, led by Pro2 +0.0042 and Ala2 +0.0057; Table S10). Both double-knockout clones showed the same opposing compositional and within-submotif signs (Table S10). Biologically, because ERAP1 cannot cleave X-Pro bonds, ^1;22^ losing ERAP1 expands lower-weight Ala2 peptides relative to higher-weight Pro2 peptides, creating a negative pooled slope even as within-Pro2 trimming preserves the expected positive P1 gradient.

### 3.6 Predicted precursor binding tracks P1 remodeling, while clonal and cross-donor variation rivals enzyme loss

Because ER aminopeptidases can both trim extended precursors into optimal lengths and cleave mature ligands, we next examined operational precursor-proxy covariates (*β*_*G*_ and 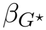 ) alongside zero-expectation clonal and cross-donor controls (Figure 4C,D; Tables S2, S3, and S6). If enzyme-dependent precursor generation dominated mature trimming, ligands whose +1 precursors bind poorly on their own (*G*_*p*_ = 1) would drop upon enzyme loss (*β*_*G*_ < 0) while susceptible P1 ligands accumulated (*β*_*D*_ > 0). Across all eight primary Birdshot and 721.221–HLA-B*51:01 fits in Table S3, however, none exhibited simultaneous positive *β*_*D*_ and negative precursor-proxy slope *β*_*G*_. Instead, the binary predicted-poor-precursor indicator stayed positive across all four Birdshot SILAC captures, reached *β*_*G*_ = +0.618 (SE = 0.096) in 721.221–HLA-B*51:01 *ERAP2* knockout, and turned negative only in 721.221–HLA-B*51:01 *ERAP1* and double knockouts where pooled *β*_*D*_ had reversed (while PF97387 *β*_*G*_ sat near zero; Table S6). Likewise, the immediate +1 upstream cleavage slope 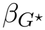 aligned positively with lower ERAP1 activity in A-375 (+0.203), Shapiro HAP1 (+0.290), and both basal and IFN-*γ*-stimulated Aranha HAP1 (+0.161 and +0.248), matching the direction of mature P1 trimming. Because ERAP1 and ERAP2 can trim N-terminally exposed precursors that are already partially anchored in the HLA class I binding groove, ^20;21^ groove binding does not protect an extended precursor from trimming, making binary predicted precursor non-binding an incomplete instrument for net peptide generation. To test sensitivity to encoding unresolved +1 flanks as non-binding (rank 100), we refitted the cross-donor Sanz-Bravo HLA-B*27:05 Hap8 versus Hap2 contrast strictly on the 3,428 peptides with uniquely mapped +1 flanks (excluding 408 unresolved entries), which shifted *β*_*D*_ from +0.080 to −0.030 (Tables S6 and S9).

To calibrate non-catalytic clonal and technical variation, we next contrasted two independent *ERAP1* /*ERAP2* double-knockout clones of 721.221–HLA-B*51:01 (*n* = 1,406; clone 1 versus clone 19) alongside within-arm replicate splits across all multi-replicate cohorts. Between the two double-knockout clones, we observed appreciable clone-associated variation (*β*_*D*_ = +0.359, SE = 0.059, right-tail *p* = 0.031, orientation-invariant two-sided permutation *p* = 0.064; Figure 4D; Table 2), which attenuated markedly within Pro2 (+0.151 ± 0.086) and Ala2 (+0.003 ± 0.167; Table S10). Clonal submotif balance thus appears to account for much of this inter-clone shift. By contrast, two separate MS acquisition batches of unedited cell line P50 remained indistinguishable from zero (*β*_*D*_ = −0.129, right-tail *p* = 0.571, two-sided *p* = 0.733; Table S2), and across 69 pairwise within-genotype biological replicate splits from all 23 multi-replicate label-free, DIA, and spectral-count arms, within-arm replicate slopes centered near zero (mean *β*_*D*_ = −0.048, median |*β*_*D*_| = 0.150 overall; median |*β*_*D*_| = 0.044 in Aranha HAP1, 0.070 in Shapiro HAP1, and 0.133 in A-375, three- to sixfold smaller than the corresponding between-arm perturbation slopes; Table S11). Cross-donor lymphoblastoid comparisons confounded with host genetic background also diverged sharply from isogenic perturbations (Figure 4C; Table S2). Specifically, HLA-B*27:05 Hap10 versus Hap2 yielded a negative slope (−0.256) opposite to the isogenic allotype 10 versus allotype 2 slope in A-375 (+0.858), and naturally *ERAP2*-deficient GM19397 (rs2248374 haplotype B homozygous) versus ERAP2-expressing GM19452^10;29^ yielded three-class *β*_*D*_ = −0.932 despite verified absence of endogenous ERAP2 peptides across all GM19397 runs (Table S6). Together, these controls indicate that single-clone submotif drift and unrelated donor backgrounds can rival or reverse catalytic P1 slopes, whereas within-arm replicate splits remain small.

### 3.7 Co-expressed HLA genotype and allele P1 residue coverage bound what an epistasis study can detect

Because most human cells co-express up to six classical HLA class I alleles, we next quantified how co-expressed competitor genotypes, mixture skew, and allele P1 substrate coverage bound multi-allelic deconvolution and enzymatic detection (Figure 6; Figure S1; Tables S4, S5, and S7). Across 100 hidden-label resamples of mono-allelic reference pools, we found that changing the co-expressed candidate genotype shifted algorithmic assignment recall by more than an order of magnitude. For HLA-C*03:04, equal-mixture median recall rose twelvefold from 6.7% (0.067) inside the six-allele Birdshot donor to 81.0% (0.810) inside three-allele HAP1 (Figure 6A). HLA-C*16:01 equal-mixture median recall likewise rose from 31.5% (0.315) in Birdshot to 71.4% (0.714) in three-allele PF97387. Unequal allele representation in antibody- or expression-skewed captures further depressed minority-allele precision relative to equal-proportion benchmarks, dropping HLA-C*16:01 below our 50% (0.50) eligibility gate in anti-HLA-A-purified PF97387 (Figure 6B; Table S4). Sequential antibody captures in the Birdshot donor corroborated these assignment shifts qualitatively, with HLA-A*29:02 falling from 79.6% of benchmark-eligible ligands in DK1G8 to 5.6% in post-A29 W6/32 (Figure 6C). Motif competition excluded psoriasis-associated HLA-C*06:02 in A-375 and left every multi-allelic line with only two to four benchmark-eligible alleles (Table S4), which limits allele-level power in pan-HLA studies by imposing coarse combinatorial permutation floors (1*/*3! = 0.167 and 1*/*4! = 0.042). Within Birdshot W6/32 (*m* = 4 eligible alleles), our reference-based composite sensitivity score *T*_ERAP2_(*h*) correlated with median absolute ligand shift |*y*_*p*_| at *ρ* = +0.800 while correlating at *ρ* = 0.000 with allele-specific *β*_*D,h*_, and reversing the length sign (−*z*(*λ*_*h*_)), omitting *λ*_*h*_, or substituting continuous ERAP2 weights left both correlations identical (*ρ* = +0.800 and 0.000; Table S5). The same three- and four-allele combinatorial floors bounded allele-level rank tests across A-375 and HAP1 (Table S5).

**Figure 6:**
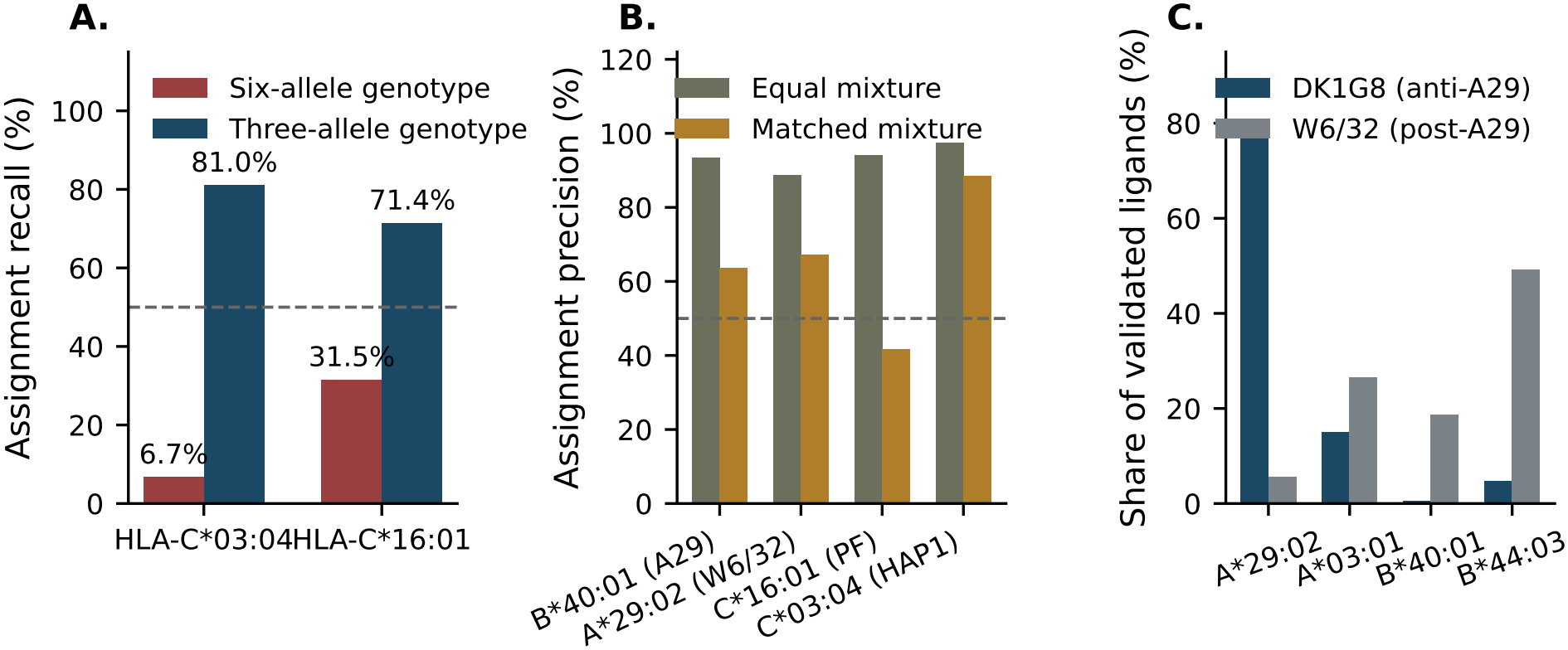
Donor genotype, sample mixture skew, and serial antibody capture bound multi-allelic ligand assignment. Algorithmic deconvolution performance across 100 hidden-label resamples of mono-allelic reference repertoires (exact values in Table S4; dashed lines mark the 50% eligibility threshold). **A**. Equal-mixture median recall for identical HLA-C alleles evaluated inside six-allele (Birdshot LCL) versus three-allele (HAP1 or PF97387) genotypes (6.7% versus 81.0% for HLA-C*03:04; 31.5% versus 71.4% for HLA-C*16:01). **B**. Median precision under equal-proportion mixtures versus exact sample-matched proportions for minority alleles in antibody-skewed or expression-skewed captures (precision 0.942 vs. 0.418 for C*16:01 in PF97387; B*40:01 0.934 vs. 0.636 in DK1G8 and 0.830 in W6/32; A*29:02 0.887 vs. 0.672 in W6/32). **C**. Empirical distribution of assigned benchmark-eligible ligands across sequential DK1G8 (anti-HLA-A29, *n* = 3,170 pooled across replicates) and W6/32 (post-A29 pan-HLA, *n* = 12,654 pooled; 94.4% mapped to HLA-B*44:03, HLA-A*03:01, and HLA-B*40:01) immunoprecipitations of the Birdshot LCL. HLA, human leukocyte antigen; IP, immunoprecipitation.

In the 92-allele mono-allelic reference atlas (17.8% basic P1 residues overall), R/K prevalence spanned two orders of magnitude from 0.41% on HLA-B*51:01 to 38.2% on HLA-A*03:01 (Table S7), mirrored experimentally from 0.94% (13 of 1,382) in 721.221–HLA-B*51:01 to 48.1% on W6/32-assigned HLA-A*03:01 (Table S6). In our fits, that scarcity compressed continuous ERAP2 weights on HLA-B*51:01 to a spread ratio of 0.38 and residualized design information *D*^⊤^*M*_*Z*_*D* = 6.2 (compared with spread ratios of 1.64–2.70 in Birdshot W6/32 and *D*^⊤^*M*_*Z*_*D* = 93.4 for ERAP1 within HLA-B*51:01 Pro2; Table 2; Table S10). Finally, bulk favorable-P1-residue spanning *S*(*h, e*) did not separate the four reported MHC-I-opathy pairs from the three comparator pairs (54.1st versus 26.4th within-enzyme percentile, exact *p* = 0.114 at a permutation floor of 0.029; Figure S1; Table S7), and adding abacavir-associated HLA-B*57:01 × ERAP1^9^ as a fifth reported pair 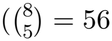 labelings, exact *p* = 0.125), scoring continuous repertoire mean *π*_*h*_ (*p* = 0.200 and 0.179), or restricting ERAP1 to its sixteen directly assayed residues (*p* = 0.229 and 0.161; Table S7) gave the same result. Canonical risk pairs HLA-B*27:05 × ERAP1 and HLA-A*29:02 × ERAP2 sat in the lowest tertile alongside Takayasu arteritis (MIM: 207600) nulls on HLA-B*52:01.^46^ Disease epistasis therefore likely acts through focal submotif remodeling rather than uniform bulk P1 coverage.

## 4 Discussion

Across twenty quantitative contrasts in seven human immunopeptidome cohorts and 92 mono-allelic reference motifs, we found that purified ERAP1 and ERAP2 cleavage preferences reach cellular repertoires in a manner shaped by each HLA class I allele’s P1 and P2 anchor composition. Purified aminopeptidase specificity scales map onto cellular immunopeptidomes unevenly across alleles because each repertoire’s anchor architecture appears to filter which biochemical preferences remain detectable and whether submotif redistribution masks within-submotif trimming. These results suggest that tests of ERAP–HLA epistasis are best read per allele and per submotif, since a pooled slope can carry the opposite sign to the within-submotif trimming it summarizes.

Our Birdshot SILAC comparisons clarify two distinct representation effects on ERAP2. Elevating leucine and methionine from modest fluorogenic rates (0.028 and 0.064) to 0.5 in the three-class grouping diluted basic-residue enrichment on basic-poor HLA-A*29:02, whereas binary {R, K} improved fit and Sanz-Bravo’s peptide-derived {A, K, M, R, Q} classification ^29^ achieved the highest in-sample variance explained. Simultaneously, cellular alanine-initiated ligands accumulated nearly as strongly as arginine-initiated ligands despite sitting at the 0.005 coumarin assay floor, confirming and quantifying the cellular alanine pattern first noted by Venema et al. ^30^, both before and after covariate and allele adjustment. Two non-exclusive mechanisms can explain why cellular leucine and alanine diverge from fluorogenic *X*-ACC rates: crystal structures of ERAP2 bound to phosphinic inhibitors show P1^′^ and P2^′^ groups engaging shallow S1^′^ and S2^′^ pockets near the catalytic zinc, ^28^ mirroring the leaving-group divergence between *X*-ACC substrates and *X*-SIINFEKL peptides established for ERAP1,^22;24^ while sequential ERAP2 cleavage of N-terminal basic residues exposes downstream hydrophobic residues and thereby generates rather than destroys leucine- and phenylalanine-initiated HLA-A*29:02 ligands. ^1;29^ Directly assaying purified ERAP2 across a matched twenty-peptide library varying only P1 for both common rs2549782 (392N and 392K) allotypes ^25^ would adjudicate between these alternatives.

Out-of-sample transfer and submotif stratification support the biological and statistical grounding of ERAP1 remodeling. First, evaluating our predefined ERAP1 weights out of sample in the independent Aranha HAP1 cohort ^38^ reproduced both positive pooled slopes and the HLA-B*40:01 > HLA-A*02:01 > HLA-C*03:04 ordering across basal and IFN-*γ*-stimulated cells, with invariant per-allele slopes despite more than twofold repertoire expansion under IFN-*γ*. Second, decomposing 721.221–HLA-B*51:01 by P2 anchor^31^ resolved its negative pooled *ERAP1*-knockout slope as Simpson’s paradox: within the dominant Pro2 submotif, P1 trimming remained strongly positive across single- and double-knockout encodings, while symmetric Kitagawa–Oaxaca decomposition showed that Pro2-to-Ala2 compositional redistribution overwhelmed the positive within-submotif gradient. At the same time, our 2 × 2 factorial interaction analysis on 721.221–HLA-B*51:01 showed why concerted ERAP1–ERAP2 heterodimer or cross-modulatory synergy ^18–20^ cannot be identified on an allele where basic P1 residues represent < 1% of ligands (*D*^⊤^*M*_*Z*_*D* ≤ 0.24 for continuous multiplicative weights), demonstrating that tests of enzymatic synergy require an allele whose anchor motif admits substrates for both enzymes.

Our diagnostics also highlight practical design constraints for multi-allelic epistasis studies. Because linear regression identifies *β*_*D*_ through the Frisch–Waugh–Lovell residualized design information *D*^⊤^*M*_*Z*_*D* rather than marginal sd(*D*) alone, reporting *D*^⊤^*M*_*Z*_*D*, incremental Δ*R*^2^, and scale-free permutation benchmarks (*t* and *β*_*D*_sd(*D*)) alongside raw slopes makes clear when a repertoire carries too little residual variation in P1 to support a slope at all. Algorithmic deconvolution recall similarly depends on the co-expressed competitor genotype—swinging twelvefold for HLA-C*03:04 across donors—while skewed captures erode minority-allele precision, which suggests that allele-targeted isolation is the safer design. ^37^ Cross-donor lymphoblastoid comparisons further diverged from isogenic contrasts, paralleling multi-allelic masking across 34 primary keratinocyte donors.^36^ Meanwhile, within-arm biological replicate splits across all 23 multi-replicate arms remained small (median |*β*_*D*_| = 0.044–0.133 in DIA and spectral-count cohorts), whereas inter-clone variation between two single-cell-derived double-knockout clones (*β*_*D*_ = +0.359, two-sided *p* = 0.064) rivaled single-enzyme slopes until stratified into Pro2 and Ala2 submotifs, confirming that multi-clone or rescue corroboration is needed when inferring catalytic effects from engineered lines.

Our study has several limitations. First, all fitted coefficients represent conditional relative-abundance associations among retained quantified ligands at steady state rather than absolute cell-surface copy numbers, direct cleavage velocities, or uniquely separated precursor-generation and mature-destruction fluxes, and trimming of partially dissociated MHC-bound precursors ^20;21^ limits binary precursor-binding proxies. Second, our ERAP1 continuous vector combines sixteen *X*-SIINFEKL measurements with four literature-derived substitutions (20.8% of reference P1 positions), our ERAP2 continuous vector places thirteen residues at an operational floor, both vectors derive from single recombinant reference allotypes while cell-line *ERAP1* allotypes and *ERAP2* rs2549782 genotypes are unreported in several deposits. ^25;26^ In addition, Birdshot SILAC quantification conditions on peptides containing at least one Phe or Tyr residue. Third, in the external Aranha HAP1 cohort, predefined ERAP1 slopes explain 0.32% and 0.47% of incremental variance in allele-fixed-effects fits (up to 0.61% across all peptides) and sit within the residue-shuffle null distribution (right-tail *p* = 0.195 and 0.167, or 0.104–0.166 across all peptides), consistent with directional and ordinal transport across basal and cytokine-stimulated states. Fourth, hidden-label deconvolution benchmarks draw from mono-allelic atlases used during MHCflurry training, so absolute recall and precision can be optimistic relative to unseen alleles; the analyzed cell lines remain limited in donor and sex diversity; and the curated disease-spanning benchmark is descriptive.

Looking ahead, a multi-clone factorial panel expressing disease-associated and comparator HLA class I alleles individually in one class I-null parental line, paired with multiple independent *ERAP1, ERAP2*, and double-knockout clones, lentiviral rescue of defined allotypes, and reciprocal-label SILAC mixtures combined before lysis, would estimate allele-by-enzyme and ERAP1–ERAP2 heterodimer interaction contrasts directly across biological clones without ligand loss from multi-allelic deconvolution. This architecture also extends to HLA-restricted adverse drug reactions: in abacavir hypersensitivity, non-covalent drug binding inside the F pocket of HLA-B*57:01 shifts C-terminal anchor accommodation to remodel the presented self-peptide repertoire, ^7;8^ and hypoactive *ERAP1* allotypes are enriched among HLA-B*57:01-positive individuals who tolerate abacavir.^9^ Because drug-free A-375 cells yielded only 132 deconvolved HLA-B*57:01 ligands with compressed P1 design information (*D*^⊤^*M*_*Z*_*D* = 2.4), testing whether reduced ERAP1 trimming limits the supply of drug-facilitated neo-self ligands will require profiling ERAP1 allotypes in abacavir-treated HLA-B*57:01 captures. Coupling such allele-resolved panels with peptide-backbone ERAP2 enzymology across rs2549782 allotypes, inferred patient haplotype activity scores, ^13^ and T-cell receptor screens ^47^ could clarify how aminopeptidase polymorphism shapes immune visibility across MHC-I-opathies, ^2^ viral evolution, ^15^ and drug hypersensitivity.^7–9^ More broadly, because each HLA class I allele filters both which N-terminal substrates enter the groove and how submotifs redistribute when trimming changes, allele-conditional immunopeptidomic architecture will likely be essential for interpreting *ERAP1* and *ERAP2* risk variants and predicting the repertoire consequences of ERAP-targeted therapy.^43;44^

## Data and code availability

All mass spectrometry immunopeptidomics datasets reanalyzed in this study are publicly available from the ProteomeXchange Consortium via the PRIDE partner repository and Zenodo: PRIDE PXD024109 and Zenodo records 3833697, 3833784, 3833778, 3833791, and 4268347; ^30^ PRIDE PXD012348; ^31^ PRIDE PXD066752; ^41^ PRIDE PXD056426; ^35^ PRIDE PXD085470; ^38^ PRIDE PXD008500; ^42^ and PRIDE PXD007679. ^29^ Mono-allelic reference atlases derive from Sarkizova et al. ^39^ and Abelin et al. ^40^ as curated in MHCflurry 2.2.0. ^32^ Complete reanalysis scripts, curated enzyme weight vectors, derived summary tables, programmatic verification code, and the five-part reproducible R Markdown report suite are publicly available at https://github.com/AsiaeeLab/erap-hla-epistasis and will be archived with a permanent Zenodo DOI upon acceptance.

## Acknowledgments

We thank the authors of the originating immunopeptidomics and biochemical studies for making their quantitative search outputs, raw data, and sample annotations publicly available. Elements of this paper were supported by National Institutes of Health grants P50GM115305, R01HG010863, R01AI152183, R21AI139021, and U01AI154659, and by institutional funds from the Department of Biostatistics, Vanderbilt University Medical Center. E.J.P. receives current primary funding from R21AI129021, U54AI205728, and the LEO Foundation.

## Author contributions

A.A. conceptualized the study, designed the statistical methodology, wrote the analysis and verification software, performed the formal reanalysis, generated the figures, and wrote the initial draft; M.S.K., S.A.M., and E.J.P. contributed immunogenetics and pharmacogenetics interpretation, methodological critique, and critical revision of the manuscript; all authors approved the final manuscript.

## Declaration of interests

E.J.P. (IIID Pty Ltd) holds patents for HLA-B*57:01 and abacavir hypersensitivity and for detection of human leukocyte antigen HLA-A*32:01 in conjunction with determining drug reaction with eosinophilia and systemic symptoms (DRESS; US12276663B2), unrelated to the current work.

E.J.P. acknowledges disclosures of consulting fees and royalties (UpToDate) and consulting fees from Johnson & Johnson, Eli Lilly, Verve, Rapt, Esperion, Glenmark, AstraZeneca, Elion, Intellia, Otsuka, Mirador, and Sarepta, unrelated to the current work. The remaining authors declare no competing interests.

## Declaration of generative AI and AI-assisted technologies in the writing process

During the preparation of this work, the authors used generative AI-assisted tools for editorial drafting, prose restructuring, and programmatic verification checks. After using these tools, the authors reviewed and edited the content as needed and take full responsibility for the content of the publication.

## Web resources

Analysis code and R Markdown reports, https://github.com/AsiaeeLab/erap-hla-epistasis

MHCflurry 2.2.0, https://github.com/openvax/mhcflurry

OMIM, https://www.omim.org/

PRIDE / ProteomeXchange, https://www.ebi.ac.uk/pride/

SciPy, https://scipy.org/

statsmodels, https://www.statsmodels.org/

Zenodo, https://zenodo.org/

## Supplemental information

Document S1 contains Figure S1 and Tables S1–S12: repertoire spanning across 92 classical HLA class I alleles and seven curated allele–enzyme pairs (Figure S1); unadjusted and covariate-adjusted per-residue abundance shifts and Phe/Tyr reference coverage in the HLA-A29 SILAC knockout capture (Table S1); reconciled regression slopes, standardized slopes, incremental Δ*R*^2^, residualized design information, and explicit right-tail and two-sided permutation *p* values across all eighteen compendium contrasts (Table S2); simultaneous terminal-residue score (*β*_*D*_) and precursor-proxy (*β*_*G*_) regression estimates (Table S3); hidden-label mono-allelic mixture validation of allele assignment across equal and sample-matched regimes (Table S4); within-donor allele-level correlations between *T* (*h*) and perturbation response including length-sign and continuous-weight sensitivities (Table S5); sensitivity regressions, deconvolved subset fits including A-375 per-allele breakdowns, upstream 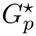 estimates, and completeness checks (Table S6); reference repertoire stability, A-375 denominators, and curated disease-pair spanning sensitivities across seven- and eight-pair sets (Table S7); SILAC Tobit censoring sensitivities, deduplication check, and covariate sensitivity in A-375 and PF97387 (Table S8); independent out-of-sample external validation in basal and IFN-*γ*-stimulated HAP1 *ERAP1*-knockout cells from Aranha et al. (Table S9); HLA-B*51:01 P2-submotif regression, symmetric Kitagawa–Oaxaca decompositions, double-knockout encoding sensitivities, and 2 × 2 factorial interaction models (Table S10); and within-genotype biological replicate-split empirical distributions alongside within-physicochemical-class and {R, K}-adjusted permutation benchmarks (Table S11); and a complete glossary of mathematical notation, peptide-level features, and statistical quantities (Table S12).

## Notes

https://github.com/AsiaeeLab/erap-hla-epistasis

## References

[1] José A. López de Castro. How ERAP1 and ERAP2 Shape the Peptidomes of Disease-Associated MHC-I Proteins. Front Immunol, 9:2463, 2018. doi: 10.3389/fimmu.2018.02463. PMID 30425713.

[2] Jonas J. W. Kuiper, Jörg C. Prinz, Efstratios Stratikos, Piotr Kuśnierczyk, Akiko Arakawa, Sebastian Springer, Dillon Mintoff, Ivan Padjen, Russka Shumnalieva, Seçil Vural, Ina Kötter, Marleen G. van de Sande, Ayşe Boyvat, Joke H. de Boer, George Bertsias, Niek de Vries, Charlotte L. M. Krieckaert, Inês Leal, Nataša Vidovič Valentinčič, Ilknur Tugal-Tutkun, Hanane El Khaldi Ahanach, Félicie Costantino, Simon Glatigny, Danijela Mrazovac Zimak, Fabian Lötscher, Floor G. Kerstens, Marija Bakula, Elsa Viera Sousa, Peter Böhm, Kees Bosman, Tony J. Kenna, Simon J. Powis, Maxime Breban, Ahmet Gul, John Bowes, Rik J. U. Lories, Johannes Nowatzky, Gerrit Jan Wolbink, Dennis G. McGonagle, Franktien Turkstra, and EULAR studygroup MHC-I-opathies. EULAR study group on ‘MHC-I-opathy’: identifying disease-overarching mechanisms across disciplines and borders. Ann Rheum Dis, 82:887–896, 2023. doi: 10.1136/ard-2022-222852. PMID 36987655.

[3] David M. Evans, Chris C. A. Spencer, Jennifer J. Pointon, Zhan Su, David Harvey, Grazyna Kochan, Udo Oppermann, Alexander Dilthey, Matti Pirinen, Millicent A. Stone, Louise Appleton, Loukas Moutsianas, Stephen Leslie, Tom Wordsworth, Tony J. Kenna, Tugce Karaderi, Gethin P. Thomas, Michael M. Ward, Michael H. Weisman, Claire Farrar, Linda A. Bradbury, Patrick Danoy, Robert D. Inman, Walter Maksymowych, Dafna Gladman, Proton Rahman, Spondyloarthritis Research Consortium of Canada (SPARCC), Ann Morgan, Helena Marzo-Ortega, Paul Bowness, Karl Gaffney, J. S. Hill Gaston, Malcolm Smith, Jacome Bruges-Armas, Ana-Rita Couto, Rosa Sorrentino, Fabiana Paladini, Manuel A. Ferreira, Huji Xu, Yu Liu, Lei Jiang, Carlos Lopez-Larrea, Roberto Díaz-Peña, Antonio López-Vázquez, Tetyana Zayats, Gavin Band, Céline Bellenguez, Hannah Blackburn, Jenefer M. Blackwell, Elvira Bramon, Suzannah J. Bumpstead, Juan P. Casas, Aiden Corvin, Nicholas Craddock, Panos Deloukas, Serge Dronov, Audrey Duncanson, Sarah Edkins, Colin Freeman, Matthew Gillman, Emma Gray, Rhian Gwilliam, Naomi Hammond, Sarah E. Hunt, Janusz Jankowski, Alagurevathi Jayakumar, Cordelia Langford, Jennifer Liddle, Hugh S. Markus, Christopher G. Mathew, Owen T. McCann, Mark I. McCarthy, Colin N. A. Palmer, Leena Peltonen, Robert Plomin, Simon C. Potter, Anna Rautanen, Radhi Ravindrarajah, Michelle Ricketts, Nilesh Samani, Stephen J. Sawcer, Amy Strange, Richard C. Trembath, Ananth C. Viswanathan, Matthew Waller, Paul Weston, Pamela Whittaker, Sara Widaa, Nicholas W. Wood, Gilean McVean, John D. Reveille, B. Paul Wordsworth, Matthew A. Brown, Peter Donnelly, Australo-Anglo-American Spondyloarthritis Consortium (TASC), and Wellcome Trust Case Control Consortium 2 (WTCCC2). Interaction between ERAP1 and HLA-B27 in ankylosing spondylitis implicates peptide handling in the mechanism for HLA-B27 in disease susceptibility. Nat Genet, 43: 761–767, 2011. doi: 10.1038/ng.873. PMID 21743469.

[4] Yohei Kirino, George Bertsias, Yoshiaki Ishigatsubo, Nobuhisa Mizuki, Ilknur Tugal-Tutkun, Emire Seyahi, Yilmaz Ozyazgan, F. Sevgi Sacli, Burak Erer, Hidetoshi Inoko, Zeliha Emrence, Atilla Cakar, Neslihan Abaci, Duran Ustek, Colleen Satorius, Atsuhisa Ueda, Mitsuhiro Takeno, Yoonhee Kim, Geryl M. Wood, Michael J. Ombrello, Akira Meguro, Ahmet Gül, Elaine F. Remmers, and Daniel L. Kastner. Genome-wide association analysis identifies new susceptibility loci for Behçet’s disease and epistasis between HLA-B*51 and ERAP1. Nat Genet, 45:202–207, 2013. doi: 10.1038/ng.2520. PMID 23291587.

[5] Genetic Analysis of Psoriasis Consortium & the Wellcome Trust Case Control Consortium 2, Amy Strange, Francesca Capon, Chris C. A. Spencer, Jo Knight, Michael E. Weale, Michael H. Allen, Anne Barton, Gavin Band, Céline Bellenguez, Judith G. M. Bergboer, Jenefer M. Blackwell, Elvira Bramon, Suzannah J. Bumpstead, Juan P. Casas, Michael J. Cork, Aiden Corvin, Panos Deloukas, Alexander Dilthey, Audrey Duncanson, Sarah Edkins, Xavier Estivill, Oliver Fitzgerald, Colin Freeman, Emiliano Giardina, Emma Gray, Angelika Hofer, Ulrike Hüffmeier, Sarah E. Hunt, Alan D. Irvine, Janusz Jankowski, Brian Kirby, Cordelia Langford, Jesús Lascorz, Joyce Leman, Stephen Leslie, Lotus Mallbris, Hugh S. Markus, Christopher G. Mathew, W. H. Irwin McLean, Ross McManus, Rotraut Mössner, Loukas Moutsianas, Asa T. Naluai, Frank O. Nestle, Giuseppe Novelli, Alexandros Onoufriadis, Colin N. A. Palmer, Carlo Perricone, Matti Pirinen, Robert Plomin, Simon C. Potter, Ramon M. Pujol, Anna Rautanen, Eva Riveira-Munoz, Anthony W. Ryan, Wolfgang Salmhofer, Lena Samuelsson, Stephen J. Sawcer, Joost Schalkwijk, Catherine H. Smith, Mona Ståhle, Zhan Su, Rachid Tazi-Ahnini, Heiko Traupe, Ananth C. Viswanathan, Richard B. Warren, Wolfgang Weger, Katarina Wolk, Nicholas Wood, Jane Worthington, Helen S. Young, Patrick L. J. M. Zeeuwen, Adrian Hayday, A. David Burden, Christopher E. M. Griffiths, Juha Kere, André Reis, Gilean McVean, David M. Evans, Matthew A. Brown, Jonathan N. Barker, Leena Peltonen, Peter Donnelly, and Richard C. Trembath. A genome-wide association study identifies new psoriasis susceptibility loci and an interaction between HLA-C and ERAP1. Nat Genet, 42:985–990, 2010. doi: 10.1038/ng.694. PMID 20953190.

[6] Tuntas Rayinda, Nick Dand, Sheila M. McSweeney, Evangelos Christou, Chuin Ying Ung, Catherine M. Stefanato, David A. Fenton, Matthew Harries, Ioulios Palamaras, Alice Tidman, Susan Holmes, Anastasia Koutalopoulou, Michael Ardern-Jones, Manjit Kaur, Sofia Papanikou, Vasiliki Chasapi, Sergio Vañó Galvan, David Saceda-Corralo, Ana Melián-Olivera, Carlos Azcarraga-Llobet, Alejandro Lobato-Berezo, Mariona Bustamante, Jordi Sunyer, Michela Valeria Rita Starace, Bianca Maria Piraccini, Isabel Pupo Wiss, Maryanne Makredes Senna, Rashmi Singh, Kathrin Hillmann, Varvara Kanti-Schmidt, Ulrike Blume-Peytavi, John A. McGrath, Michael A. Simpson, and Christos Tziotzios. Epistasis of ERAP1 With 4 Major Histocompatibility Complex Class I Alleles in Frontal Fibrosing Alopecia: A Genome-Wide Association Study Meta-Analysis. JAMA Dermatol, 161:310–314, 2025. doi: 10.1001/jamadermatol.2024.6434. PMID 39937552.

[7] Patricia T. Illing, Julian P. Vivian, Nadine L. Dudek, Lyudmila Kostenko, Zhenjun Chen, Mandvi Bharadwaj, John J. Miles, Lars Kjer-Nielsen, Stephanie Gras, Nicholas A. Williamson, Scott R. Burrows, Anthony W. Purcell, Jamie Rossjohn, and James McCluskey. Immune self-reactivity triggered by drug-modified HLA-peptide repertoire. Nature, 486:554–558, 2012. doi: 10.1038/nature11147. PMID 22722860.

[8] David A. Ostrov, Barry J. Grant, Yuri A. Pompeu, John Sidney, Mikkel Harndahl, Scott Southwood, Carla Oseroff, Shun Lu, Jean Jakoncic, Cesar Augusto F. de Oliveira, Lun Yang, Hu Mei, Leming Shi, Jeffrey Shabanowitz, A. Michelle English, Amanda Wriston, Andrew Lucas, Elizabeth Phillips, Simon Mallal, Howard M. Grey, Alessandro Sette, Donald F. Hunt, Soren Buus, and Bjoern Peters. Drug hypersensitivity caused by alteration of the MHC-presented self-peptide repertoire. Proc Natl Acad Sci U S A, 109:9959–9964, 2012. doi: 10.1073/pnas.1207934109. PMID 22645359.

[9] Rebecca Pavlos, Pooja Deshpande, Abha Chopra, Shay Leary, Kaija Strautins, David Nolan, Daren Thorborn, Mark Shaefer, Andri Rauch, David Dunn, Julio Montaner, Anita Rachlis, Coral-Ann Almeida, Linda Choo, Ian James, Alec J. Redwood, Yueran Li, Silvana Gaudieri, Simon A. Mallal, and Elizabeth J. Phillips. New genetic predictors for abacavir tolerance in HLA-B*57:01 positive individuals. Hum Immunol, 81:300–304, 2020. doi: 10.1016/j.humimm.2020.02.011. PMID 32173028.

[10] Aida M. Andrés, Megan Y. Dennis, Warren W. Kretzschmar, Jennifer L. Cannons, Shih-Queen Lee-Lin, Belen Hurle, NISC Comparative Sequencing Program, Pamela L. Schwartzberg, Scott H. Williamson, Carlos D. Bustamante, Rasmus Nielsen, Andrew G. Clark, and Eric D. Green. Balancing selection maintains a form of ERAP2 that undergoes nonsense-mediated decay and affects antigen presentation. PLoS Genet, 6:e1001157, 2010. doi: 10.1371/journal.pgen.1001157. PMID 20976248.

[11] Piotr Kuśnierczyk. To Be or Not to Be: The Case of Endoplasmic Reticulum Aminopeptidase 2. Front Immunol, 13:902567, 2022. doi: 10.3389/fimmu.2022.902567. PMID 35769458.

[12] Jonas J. W. Kuiper, Jessica Van Setten, Stephan Ripke, Ruben Van ‘T Slot, Flip Mulder, Tom Missotten, G. Seerp Baarsma, Laurent C. Francioli, Sara L. Pulit, Carolien G. F. De Kovel, Ninette Ten Dam-Van Loon, Anneke I. Den Hollander, Paulien Huis in het Veld, Carel B. Hoyng, Miguel Cordero-Coma, Javier Martín, Victor Llorenç, Bharti Arya, Dhanes Thomas, Steven C. Bakker, Roel A. Ophoff, Aniki Rothova, Paul I. W. De Bakker, Tuna Mutis, and Bobby P. C. Koeleman. A genome-wide association study identifies a functional ERAP2 haplotype associated with birdshot chorioretinopathy. Hum Mol Genet, 23:6081–6087, 2014. doi: 10.1093/hmg/ddu307. PMID 24957906.

[13] Jordan Loeliger, Sahar Gelfman, Eli A. Stahl, Arden Moscati, Xiaodong Bai, Dominique Monnet, Linda Imikirene, Souhila Kecili, Thierry Tabary, Jacques Cohen, and Antoine P. Brézin. The Impact of ERAP1 and ERAP2 Haplotype Combinations on Susceptibility and Severity of Birdshot Chorioretinitis. Invest Ophthalmol Vis Sci, 67:51, 2026. doi: 10.1167/iovs.67.1.51. PMID 41575441.

[14] Philip C. Robinson, Mary-Ellen Costello, Paul Leo, Linda A. Bradbury, Kelly Hollis, Adrian Cortes, Seunghun Lee, Kyung Bin Joo, Seung-Cheol Shim, Michael Weisman, Michael Ward, Xiaodong Zhou, Henri-Jean Garchon, Gilles Chiocchia, Johannes Nossent, Benedicte A. Lie, Øystein Førre, Jaakko Tuomilehto, Kari Laiho, Lei Jiang, Yu Liu, Xin Wu, Dirk Elewaut, Ruben Burgos-Vargas, Lianne S. Gensler, Simon Stebbings, Nigil Haroon, Juan Mulero, Jose Luis Fernandez-Sueiro, Miguel A. Gonzalez-Gay, Carlos Lopez-Larrea, Paul Bowness, Karl Gafney, J. S. Hill Gaston, Dafna D. Gladman, Proton Rahman, Walter P. Maksymowych, Huji Xu, Irene E. van der Horst-Bruinsma, Chung-Tei Chou, Raphael Valle-Oñate, María Consuelo Romero-Sánchez, Inger Myrnes Hansen, Fernando M. Pimentel-Santos, Robert D. Inman, Javier Martin, Maxime Breban, David Evans, John D. Reveille, Tae-Hwan Kim, B. Paul Wordsworth, and Matthew A. Brown. ERAP2 is associated with ankylosing spondylitis in HLA-B27-positive and HLA-B27-negative patients. Ann Rheum Dis, 74:1627–1629, 2015. doi: 10.1136/annrheumdis-2015-207416. PMID 25917849.

[15] Marwah Al-Kaabi, Pooja Deshpande, Martin Firth, Rebecca Pavlos, Abha Chopra, Hamed Basiri, Jennifer Currenti, Eric Alves, Spyros Kalams, Jacques Fellay, Elizabeth Phillips, Simon Mallal, Mina John, and Silvana Gaudieri. Epistatic interaction between ERAP2 and HLA modulates HIV-1 adaptation and disease outcome in an Australian population. PLoS Pathog, 20:e1012359, 2024. doi: 10.1371/journal.ppat.1012359. PMID 38980912.

[16] Irini Evnouchidou, Despoina Koumantou, Mathilde Nugue, and Loredana Saveanu. M1-aminopeptidase family - beyond antigen-trimming activities. Curr Opin Immunol, 83:102337, 2023. doi: 10.1016/j.coi.2023.102337. PMID 37216842.

[17] Shih-Chung Chang, Frank Momburg, Nidhi Bhutani, and Alfred L. Goldberg. The ER aminopeptidase, ERAP1, trims precursors to lengths of MHC class I peptides by a “molecular ruler” mechanism. Proc Natl Acad Sci U S A, 102:17107–17112, 2005. doi: 10.1073/pnas.0500721102. PMID 16286653.

[18] Adrian Martín-Esteban, Jesus Contreras Rodriguez, David Peske, Jose A. Lopez de Castro, Nilabh Shastri, and Scheherazade Sadegh-Nasseri. The ER Aminopeptidases, ERAP1 and ERAP2, synergize to self-modulate their respective activities. Front Immunol, 13:1066483, 2022. doi: 10.3389/fimmu.2022.1066483. PMID 36569828.

[19] Loredana Saveanu, Oliver Carroll, Vivian Lindo, Margarita Del Val, Daniel Lopez, Yves Lepelletier, Fiona Greer, Lutz Schomburg, Doriana Fruci, Gabriele Niedermann, and Peter M. van Endert. Concerted peptide trimming by human ERAP1 and ERAP2 aminopeptidase complexes in the endoplasmic reticulum. Nat Immunol, 6:689–697, 2005. doi: 10.1038/ni1208. PMID 15908954.

[20] Hanna Chen, Lenong Li, Mirjana Weimershaus, Irini Evnouchidou, Peter van Endert, and Marlene Bouvier. ERAP1-ERAP2 dimers trim MHC I-bound precursor peptides; implications for understanding peptide editing. Sci Rep, 6:28902, 2016. doi: 10.1038/srep28902. PMID 27514473.

[21] Athanasios Papakyriakou, Emma Reeves, Mary Beton, Halina Mikolajek, Leon Douglas, Grace Cooper, Tim Elliott, Jörn M. Werner, and Edward James. The partial dissociation of MHC class I-bound peptides exposes their N terminus to trimming by endoplasmic reticulum aminopeptidase 1. J Biol Chem, 293:7538–7548, 2018. doi: 10.1074/jbc.RA117.000313. PMID 29599287.

[22] Arron Hearn, Ian A. York, and Kenneth L. Rock. The specificity of trimming of MHC class I-presented peptides in the endoplasmic reticulum. J Immunol, 183:5526–5536, 2009. doi: 10.4049/jimmunol.0803663. PMID 19828632.

[23] Irini Evnouchidou, Frank Momburg, Athanasios Papakyriakou, Angeliki Chroni, Leondios Leondiadis, Shih-Chung Chang, Alfred L. Goldberg, and Efstratios Stratikos. The internal sequence of the peptide-substrate determines its N-terminus trimming by ERAP1. PLoS One, 3:e3658, 2008. doi: 10.1371/journal.pone.0003658. PMID 18987748.

[24] Efthalia Zervoudi, Athanasios Papakyriakou, Dimitra Georgiadou, Irini Evnouchidou, Anna Gajda, Marcin Poreba, Guy S. Salvesen, Marcin Drag, Akira Hattori, Luc Swevers, Dionisios Vourloumis, and Efstratios Stratikos. Probing the S1 specificity pocket of the aminopeptidases that generate antigenic peptides. Biochem J, 435:411–420, 2011. doi: 10.1042/bj20102049. PMID 21314638.

[25] Irini Evnouchidou, James Birtley, Sergey Seregin, Athanasios Papakyriakou, Efthalia Zervoudi, Martina Samiotaki, George Panayotou, Petros Giastas, Olivia Petrakis, Dimitris Georgiadis, Andrea Amalfitano, Emmanuel Saridakis, Irene M. Mavridis, and Efstratios Stratikos. A common single nucleotide polymorphism in endoplasmic reticulum aminopeptidase 2 induces a specificity switch that leads to altered antigen processing. J Immunol, 189:2383–2392, 2012. doi: 10.4049/jimmunol.1200918. PMID 22837489.

[26] Jonathan P. Hutchinson, Ioannis Temponeras, Jonas Kuiper, Adrian Cortes, Justyna Korczynska, Semra Kitchen, and Efstratios Stratikos. Common allotypes of ER aminopeptidase 1 have substrate-dependent and highly variable enzymatic properties. J Biol Chem, 296:100443, 2021. doi: 10.1016/j.jbc.2021.100443. PMID 33617882.

[27] Galateia Georgaki, Anastasia Mpakali, Myrto Trakada, Athanasios Papakyriakou, and Efstratios Stratikos. Polymorphic positions 349 and 725 of the autoimmunity-protective allotype 10 of ER aminopeptidase 1 are key in determining its unique enzymatic properties. Front Immunol, 15:1415964, 2024. doi: 10.3389/fimmu.2024.1415964. PMID 39493758.

[28] Anastasia Mpakali, Dimitris Georgiadis, Efstratios Stratikos, and Petros Giastas. Inhibitor-Dependent Usage of the S1’ Specificity Pocket of ER Aminopeptidase 2. ACS Med Chem Lett, 13:218–224, 2022. doi: 10.1021/acsmedchemlett.1c00582. PMID 35178178.

[29] Alejandro Sanz-Bravo, Adrian Martín-Esteban, Jonas J. W. Kuiper, Marina García-Peydró, Eilon Barnea, Arie Admon, and José A. López de Castro. Allele-specific alterations in the peptidome underlie the joint association of HLA-A*29:02 and endoplasmic reticulum aminopeptidase 2 (ERAP2) with birdshot chorioretinopathy. Mol Cell Proteomics, 17:1564–1577, 2018. doi: 10.1074/mcp.RA118.000778.

[30] Wouter J. Venema, Sanne Hiddingh, Joke H. de Boer, Frans H. J. Claas, Arend Mulder, Anneke I. den Hollander, Efstratios Stratikos, Siranush Sarkizova, Lars T. van der Veken, George M. C. Janssen, Peter A. van Veelen, and Jonas J. W. Kuiper. ERAP2 increases the abundance of a peptide submotif highly selective for the birdshot uveitis-associated HLA-A29. Front Immunol, 12:634441, 2021. doi: 10.3389/fimmu.2021.634441.

[31] Pablo Guasp, Elena Lorente, Adrian Martín-Esteban, Eilon Barnea, Paolo Romania, Doriana Fruci, Jonas J. W. Kuiper, Arie Admon, and José A. López de Castro. Redundancy and complementarity between ERAP1 and ERAP2 revealed by their effects on the Behçet’s disease-associated HLA-B*51 peptidome. Mol Cell Proteomics, 18:1491–1510, 2019. doi: 10.1074/mcp. RA119.001515.

[32] Timothy J. O’Donnell, Alex Rubinsteyn, and Uri Laserson. MHCflurry 2.0: Improved Pan-Allele Prediction of MHC Class I-Presented Peptides by Incorporating Antigen Processing. Cell Syst, 11:42–48.e7, 2020. doi: 10.1016/j.cels.2020.06.010. PMID 32711842.

[33] Birkir Reynisson, Bruno Alvarez, Sinu Paul, Bjoern Peters, and Morten Nielsen. NetMHCpan-4.1 and NetMHCIIpan-4.0: improved predictions of MHC antigen presentation by concurrent motif deconvolution and integration of MS MHC eluted ligand data. Nucleic Acids Res, 48: W449–W454, 2020. doi: 10.1093/nar/gkaa379. PMID 32406916.

[34] Thomas Stranzl, Mette Voldby Larsen, Claus Lundegaard, and Morten Nielsen. NetCTLpan: pan-specific MHC class I pathway epitope predictions. Immunogenetics, 62:357–368, 2010. doi: 10.1007/s00251-010-0441-4. PMID 20379710.

[35] Ilja E. Shapiro, Clélia Maschke, Justine Michaux, Huisong Pak, Laura Wessling, Tamara Verkerk, Robbert Spaapen, and Michal Bassani-Sternberg. Deleterious KOs in the HLA Class I Antigen Processing and Presentation Machinery Induce Distinct Changes in the Immunopeptidome. Mol Cell Proteomics, 24:100951, 2025. doi: 10.1016/j.mcpro.2025.100951.

[36] Sofie Jørgensen, Lasse Kronborg, Jacob Skallerup, Trine Bertelsen, Kasper Fjellhaugen Hjuler, Allan Stensballe, and Claus Johansen. Impact of the functional ERAP2 rs2248374 polymorphism on the HLA class I immunopeptidome in primary human epidermal keratinocytes. Hum Immunol, 87:112079, 2026. doi: 10.1016/j.humimm.2026.112079. PMID 42735508.

[37] Shima Mecklenbräuker, Piotr Skoczylas, Paweł Biernat, Badeel Kh. Q. Zaghla, Bilge Atay, Mai Hossam, Bartłomiej Król-Józaga, Maciej Jasiński, Victor Murcia Pienkowski, Anna Sanecka-Duin, Oliver Popp, Mohamed Haji, Rafał Szatanek, Philipp Mertins, Jan Kaczmarczyk, Ulrich Keller, Agnieszka Blum, and Martin G. Klatt. Identification of MHC Ligands Through Allele-Guided Isolation Combined With Machine Learning for Improved MHC Assignment Using ARDisplay-I. Mol Cell Proteomics, 25:101560, 2026. doi: 10.1016/j.mcpro.2026.101560. PMID 41903651.

[38] Ritchlynn Aranha, Mohadeseh Dastpeyman, Kirti Pandey, Mohammadreza Dorvash, Rochelle Ayala, Nathan P. Croft, and Anthony W. Purcell. Cytokine-Mediated Plasticity in the Molecular Requirements for Peptide-Loading Complex Formation and Antigen Presentation. Cells, 15 (20):1914, 2026. doi: 10.3390/cells15201914. PMID 42929886.

[39] Siranush Sarkizova, Susan Klaeger, Phuong M. Le, Letitia W. Li, Giacomo Oliveira, Hasmik Keshishian, Christina R. Hartigan, Wandi Zhang, David A. Braun, Keith L. Ligon, Pavan Bachireddy, Ioannis K. Zervantonakis, Jennifer M. Rosenbluth, Tamara Ouspenskaia, Travis Law, Sune Justesen, Jonathan Stevens, William J. Lane, Thomas Eisenhaure, Guang Lan Zhang, Karl R. Clauser, Nir Hacohen, Steven A. Carr, Catherine J. Wu, and Derin B. Keskin. A large peptidome dataset improves HLA class I epitope prediction across most of the human population. Nat Biotechnol, 38:199–209, 2020. doi: 10.1038/s41587-019-0322-9. PMID 31844290.

[40] Jennifer G. Abelin, Derin B. Keskin, Siranush Sarkizova, Christina R. Hartigan, Wandi Zhang, John Sidney, Jonathan Stevens, William Lane, Guang Lan Zhang, Thomas M. Eisenhaure, Karl R. Clauser, Nir Hacohen, Michael S. Rooney, Steven A. Carr, and Catherine J. Wu. Mass Spectrometry Profiling of HLA-Associated Peptidomes in Mono-allelic Cells Enables More Accurate Epitope Prediction. Immunity, 46(2):315–326, 2017. doi: 10.1016/j.immuni.2017.02.007. PMID 28228285.

[41] Martha Nikopaschou, Martina Samiotaki, Anna Kannavou, Nikolaos V. Angelis, Ourania Tsitsilonis, George Panayotou, and Efstratios Stratikos. ERAP1 allotypes 2 and 10 differentially regulate the immunopeptidome of melanocytes. Immunology, 177:398–412, 2026. doi: 10.1111/imm.70056.

[42] Alejandro Sanz-Bravo, Carlos Alvarez-Navarro, Adrian Martín-Esteban, Eilon Barnea, Arie Admon, and José A. López de Castro. Ranking the contribution of ankylosing spondylitis-associated endoplasmic reticulum aminopeptidase 1 (ERAP1) polymorphisms to shaping the HLA-B*27 peptidome. Mol Cell Proteomics, 17:1308–1323, 2018. doi: 10.1074/mcp.RA117.000565.

[43] Ioannis Temponeras, Martina Samiotaki, Despoina Koumantou, Martha Nikopaschou, Jonas J. W. Kuiper, George Panayotou, and Efstratios Stratikos. Distinct modulation of cellular immunopeptidome by the allosteric regulatory site of ER aminopeptidase 1. Eur J Immunol, 53:e2350449, 2023. doi: 10.1002/eji.202350449. PMID 37134263.

[44] Martha Nikopaschou, Martina Samiotaki, Elli-Anna Stylianaki, Kamila Król, Paula Gragera, Aroosha Raja, Vassilis Aidinis, Angeliki Chroni, Doriana Fruci, George Panayotou, and Efstratios Stratikos. ERAP1 Activity Modulates the Immunopeptidome but Also Affects the Proteome, Metabolism, and Stress Responses in Cancer Cells. Mol Cell Proteomics, 24:100964, 2025. doi: 10.1016/j.mcpro.2025.100964. PMID 40189142.

[45] Noel García-Medel, Alejandro Sanz-Bravo, Carlos Alvarez-Navarro, Patricia Gómez-Molina, Eilon Barnea, Miguel Marcilla, Arie Admon, and José A. López de Castro. Peptide handling by HLA-B27 subtypes influences their biological behavior, association with ankylosing spondylitis and susceptibility to endoplasmic reticulum aminopeptidase 1 (ERAP1). Mol Cell Proteomics, 13:3367–3380, 2014. doi: 10.1074/mcp.M114.039214. PMID 25187574.

[46] Desiré Casares-Marfil, Güher Saruhan-Direskeneli, Peter C. Grayson, Enrico Tombetti, Lindi Jiang, Peter A. Merkel, Haner Direskeneli, and Amr H. Sawalha. Exploring the genetic interaction between ERAP1/ERAP2 and HLA-B*52:01 in Takayasu arteritis. Rheumatology (Oxford), 65:keaf544, 2026. doi: 10.1093/rheumatology/keaf544. PMID 41100049.

[47] Nan Wang, Hugh Yeh, Ben Lai, Jason Perera, Kevin M. Jude, Isabel Risch, Joy Um, Xiaojing Chen, Xinyu Xiang, Chunyu Wang, Liu Daisy Liu, Xinbo Yang, Michael A. Paley, Aly A. Khan, and K. Christopher Garcia. Deep peptide recognition profiling decodes TCR specificity and enables disease-associated antigen discovery. Nat Biotechnol, 2026. doi: 10.1038/s41587-026-03128-x.

