## Supplementary material for "HLA class I anchor architecture determines which ERAP1 and ERAP2 trimming preferences reach the cellular peptide repertoire": Document S1. Supplemental Information (Figure S1, Tables S1-S12)


*Contains Figure S1 and Tables S1–S12.*

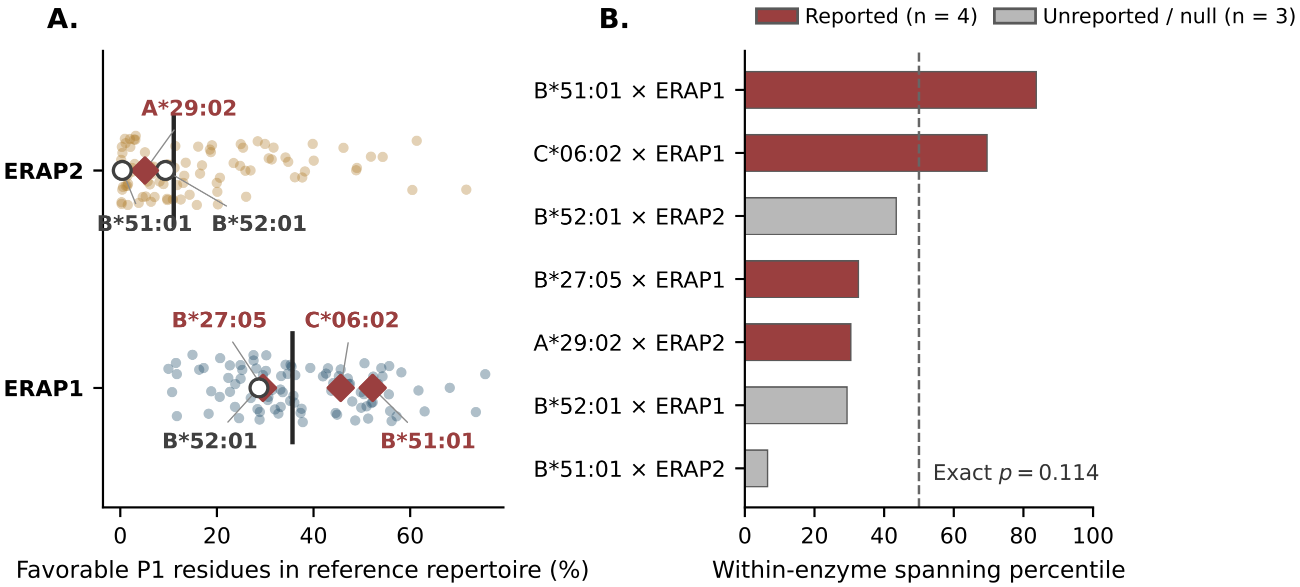



**Figure S1: Repertoire spanning across 92 classical HLA class I alleles and seven curated allele–enzyme pairs.** Raw repertoire spanning $S(h, e)$ measures the fraction of mono-allelic reference ligands carrying a favorable P1 residue (L, M, F, A, I, Y, C for ERAP1; R, K for ERAP2), with within-enzyme percentile rank $P_S(h, e)$ shown in Panel B. **A.** Distribution of $S(h, e)$ across 92 classical HLA-I alleles (vertical black bars mark enzyme medians), highlighting four reported disease-associated pairs (filled red diamonds) and three unreported or published-null pairs (open circles). **B.** Within-enzyme spanning percentiles $P_S(h, e)$ of the seven curated pairs (exact one-sided permutation $p = 0.114$ across $\binom{7}{4} = 35$ labelings, permutation floor 0.029; dashed line marks the 50th percentile). ERAP, endoplasmic reticulum aminopeptidase; HLA, human leukocyte antigen.


[1]Department of Biostatistics, Vanderbilt University Medical Center, Nashville, TN 37203, USA. [2]Division of Allergy, Pulmonary and Critical Care Medicine, Department of Medicine, Vanderbilt University Medical Center, Nashville, TN 37232, USA. [3]Division of Infectious Diseases, Department of Medicine, Vanderbilt University Medical Center, Nashville, TN 37232, USA. [4]Center for Drug Safety and Immunology, Vanderbilt University Medical Center, Nashville, TN 37232, USA. [5]Institute for Immunology and Infectious Diseases, Murdoch University, Perth, WA 6150, Australia. [*]Correspondence: amir.asiaeetaheri@vumc.org (A.A.), elizabeth.j.phillips@vumc.org (E.J.P.)

**Table S1: Per-residue abundance shifts in the HLA-A29 SILAC knockout capture.**

| | | | Replicate 1 ($n = 2{,}087$) | | | | | Replicate 2 ($n = 1{,}863$) | | | |
|---|---|---|---|---|---|---|---|---|---|---|---|
| P1 | Fluor. bin[a] | $w_{\text{cont}}$ | $n$ | Mean (SE) | Adj. (SE)[b] | Median | Rk (Adj.) | $n$ | Mean (SE) | Adj. (SE)[b] | Median (Rk / Adj.) |
| R | favorable | 1.000 | 160 | +0.97 (0.12) | +1.06 (0.13) | +0.87 | 1 (1) | 94 | +0.62 (0.21) | +0.89 (0.24) | +0.78 (1 / 1) |
| A | refractory | 0.005 | 144 | +0.76 (0.16) | +0.79 (0.16) | +0.94 | 2 (2) | 130 | +0.59 (0.18) | +0.64 (0.18) | +0.93 (2 / 2) |
| K | favorable | 0.156 | 135 | +0.76 (0.13) | +0.79 (0.15) | +0.81 | 3 (3) | 106 | +0.34 (0.21) | +0.51 (0.22) | +0.72 (4 / 3) |
| Q | refractory | 0.015 | 64 | +0.58 (0.14) | +0.62 (0.14) | +0.66 | 4 (4) | 57 | +0.28 (0.23) | +0.41 (0.22) | +0.59 (5 / 5) |
| S | refractory | 0.005 | 168 | +0.31 (0.14) | +0.33 (0.14) | +0.43 | 5 (5) | 156 | +0.24 (0.17) | +0.26 (0.16) | +0.46 (6 / 6) |
| G | refractory | 0.005 | 62 | +0.28 (0.26) | +0.26 (0.27) | +0.60 | 6 (6) | 65 | +0.48 (0.21) | +0.47 (0.22) | +0.56 (3 / 4) |
| H | refractory | 0.015 | 86 | +0.11 (0.17) | +0.10 (0.17) | +0.24 | 7 (7) | 68 | −0.32 (0.27) | −0.30 (0.26) | +0.13 (8 / 8) |
| M | neutral | 0.064 | 63 | −0.02 (0.15) | −0.02 (0.15) | +0.19 | 8 (8) | 47 | −0.27 (0.24) | −0.37 (0.23) | +0.13 (7 / 9) |
| T | refractory | 0.005 | 92 | −0.09 (0.18) | −0.09 (0.18) | +0.27 | 9 (9) | 85 | −0.41 (0.21) | −0.42 (0.20) | +0.08 (9 / 10) |
| N | refractory | 0.005 | 88 | −0.31 (0.19) | −0.29 (0.18) | +0.07 | 10 (10) | 70 | −1.01 (0.32) | −0.97 (0.30) | +0.06 (16 / 16) |
| C | refractory | 0.005 | 39 | −0.39 (0.32) | −0.34 (0.32) | −0.03 | 11 (11) | 28 | −0.59 (0.45) | −0.48 (0.43) | −0.01 (12 / 11) |
| Y | refractory | 0.012 | 284 | −0.47 (0.10) | −0.51 (0.11) | −0.11 | 12 (13) | 261 | −0.51 (0.13) | −0.62 (0.14) | −0.10 (11 / 13) |
| E | refractory | 0.005 | 30 | −0.57 (0.34) | −0.40 (0.33) | −0.12 | 13 (12) | 40 | −1.38 (0.45) | −0.94 (0.42) | −0.30 (18 / 14) |
| V | refractory | 0.005 | 144 | −0.60 (0.18) | −0.63 (0.18) | −0.05 | 14 (14) | 142 | −0.48 (0.17) | −0.53 (0.16) | −0.01 (10 / 12) |
| I | refractory | 0.005 | 114 | −0.62 (0.18) | −0.70 (0.18) | −0.20 | 15 (15) | 109 | −0.81 (0.22) | −1.01 (0.21) | −0.23 (14 / 17) |
| F | refractory | 0.005 | 222 | −0.66 (0.11) | −0.71 (0.12) | −0.32 | 16 (16) | 218 | −0.86 (0.14) | −0.96 (0.15) | −0.30 (15 / 15) |
| L | neutral | 0.028 | 133 | −0.99 (0.20) | −1.02 (0.20) | −0.36 | 17 (18) | 132 | −1.25 (0.22) | −1.31 (0.21) | −0.42 (17 / 18) |
| D | refractory | 0.005 | 19 | −1.06 (0.62) | −0.85 (0.60) | −0.10 | 18 (17) | 17 | −0.74 (0.73) | −0.28 (0.68) | +0.09 (13 / 7) |
| P | refractory | 0.005 | 8 | −1.28 (1.20) | −1.20 (1.08) | +0.18 | 19 (19) | 6 | −2.01 (1.50) | −1.77 (1.30) | −0.42 (20 / 19) |
| W | refractory | 0.005 | 32 | −1.60 (0.43) | −1.65 (0.42) | −0.93 | 20 (20) | 32 | −1.98 (0.45) | −2.04 (0.43) | −1.78 (19 / 20) |

Unadjusted mean, standard error of the mean (SE), covariate-adjusted mean (HC1 SE), median, and descending mean rank (unadjusted / adjusted) of $\log_2(\text{KO/WT})$ across quantified ligands in the DK1G8 anti-HLA-A29 immunoprecipitations (Zenodo 3833697 and 3833784). [a]Fluor. bin denotes the three-class fluorogenic threshold grouping (R, K $= 1.0$; M, L $= 0.5$; sixteen residues $= 0.0$; by contrast, Sanz-Bravo et al., 2018b classified A, K, M, R, Q as ERAP2-susceptible). [b]Covariate-adjusted means are estimated at centered sample means of $G_p$, peptide length, and $\log_{10} A_{\text{WT},p}$; when additionally adjusting for donor allele fixed effects ($n = 1{,}688$ and 1,482) or restricting strictly to HLA-A*29:02-assigned ligands ($n = 1{,}329$ and 1,193), R, K, and A remain the top three residues in every specification (HLA-A*29:02-only adjusted means in Rep. 1 / Rep. 2: R $+1.46 \pm 0.23$ / $+1.14 \pm 0.67$, K $+1.35 \pm 0.21$ / $+1.25 \pm 0.40$, A $+1.13 \pm 0.15$ / $+0.77 \pm 0.23$, L $-0.98 \pm 0.24$ / $-1.13 \pm 0.24$ at rank 19). In the mono-allelic reference atlas, 95.6% (1,086/1,136) of HLA-A*29:02 ligands contain Phe or Tyr (90.8% at P$\Omega$) versus 63.7% across the six Birdshot donor alleles and 60.0% across all 92 alleles. Among peptides quantified in both heavy and light SILAC channels ($n = 1{,}970$ and 1,697), mean $\log_2(\text{KO/WT})$ remained highest for arginine ($+1.12$, $+1.03$) and alanine ($+1.03$, $+1.00$) while attenuating leucine ($-0.21$, $-0.35$).

**Table S2: Reconciled terminal-residue score slopes, design information, and permutation probabilities across all eighteen compendium contrasts.**

| System | Perturbation and capture | Encoding | $n$ | $\beta_D$ (SE)[a] | $\Delta R^2$ (%)[b] | $D^\top M_Z D$[c] | $p_{\text{right}}$[d] | $p_{\text{two}}$[d] | Compl. adj. |
| --- | --- | --- | --- | --- | --- | --- | --- | --- | --- |
| *Isogenic, natural cell line* | | | | | | | | | |
| Birdshot LCL | ERAP2 KO, A29 IP rep. 1 | cont. | 2,087 | +1.165 (0.149) | 2.13 | 120.5 | 0.004 | 0.090 | — |
| Birdshot LCL | ERAP2 KO, A29 IP rep. 1 | 3-class | 2,087 | +0.747 (0.123) | 1.64 | 225.1 | 0.063 | 0.115 | — |
| Birdshot LCL | ERAP2 KO, A29 IP rep. 2 | cont. | 1,863 | +1.202 (0.250) | 1.17 | 75.6 | 0.009 | 0.088 | — |
| Birdshot LCL | ERAP2 KO, A29 IP rep. 2 | 3-class | 1,863 | +0.540 (0.175) | 0.53 | 171.5 | 0.158 | 0.305 | — |
| Birdshot LCL | ERAP2 KO, W6/32 IP rep. 1 | cont. | 8,011 | +1.318 (0.070) | 3.56 | 779.3 | 0.035 | 0.129 | — |
| Birdshot LCL | ERAP2 KO, W6/32 IP rep. 1 | 3-class | 8,011 | +1.203 (0.056) | 5.07 | 1,331.5 | 0.009 | 0.045 | — |
| Birdshot LCL | ERAP2 KO, W6/32 IP rep. 2 | cont. | 8,195 | +1.314 (0.083) | 2.74 | 800.4 | 0.053 | 0.192 | — |
| Birdshot LCL | ERAP2 KO, W6/32 IP rep. 2 | 3-class | 8,195 | +1.249 (0.065) | 4.22 | 1,366.2 | 0.016 | 0.077 | — |
| PF97387 | ERAP2 gain (mock vs. ERAP2, FE) | 3-class | 2,911 | +0.215 (0.063) | 0.29 | 259.2 | 0.096 | 0.224 | +0.220 |
| PF97387 | Parental vs. ERAP2 (FE) | 3-class | 1,514 | +0.068 (0.107) | 0.02 | 94.2 | 0.372 | 0.701 | +0.109 |
| A-375 | ERAP1 allotype 10 vs. 2 (FE) | cont. | 1,494 | +0.858 (0.172) | 1.73 | 51.3 | 0.049 | 0.086 | +0.782 |
| HAP1 (Shapiro) | ERAP1 KO vs. WT (FE) | cont. | 6,260 | +0.470 (0.098) | 0.24 | 259.2 | 0.070 | 0.262 | +0.387 |
| *Isogenic, class I-null transfectant (721.221–HLA-B*51:01)* | | | | | | | | | |
| 721.221–B*51:01 | ERAP1 KO vs. WT | cont. | 1,317 | −0.327 (0.108) | 0.68 | 165.8 | 0.755 | 0.455 | −0.320 |
| 721.221–B*51:01 | ERAP2 KO vs. WT | 3-class | 1,382 | +0.195 (0.131) | 0.15 | 73.5 | 0.170 | 0.298 | +0.215 |
| 721.221–B*51:01 | ERAP1/2 double KO, c1 vs. WT | max | 1,085 | −0.370 (0.158) | 0.40 | 141.8 | 0.888 | 0.257 | −0.332 |
| 721.221–B*51:01 | ERAP1/2 double KO, c19 vs. WT | max | 1,138 | −0.580 (0.151) | 0.97 | 146.3 | 0.935 | 0.148 | −0.554 |
| *Cross-line contrasts (enzyme status confounded with donor background)* | | | | | | | | | |
| Sanz-Bravo B*27 | ERAP1 Hap10 (P50) vs. Hap2 | cont. | 4,343 | −0.256 (0.109) | 0.12 | 164.2 | 0.654 | 0.596 | −0.241 |
| Sanz-Bravo B*27 | ERAP1 Hap3 (LG2) vs. Hap2 | cont. | 3,772 | −0.324 (0.094) | 0.23 | 144.7 | 0.981 | 0.075 | −0.326 |
| Sanz-Bravo B*27 | ERAP1 Hap8 (C1R05) vs. Hap2 | cont. | 3,836 | +0.080 (0.143) | 0.01 | 145.1 | 0.438 | 0.843 | +0.070 |
| Sanz-Bravo GM | GM19397 (ERAP2−) vs. GM19452 | 3-class | 1,163 | −0.932 (0.202) | 2.70 | 102.1 | 0.990 | 0.013 | −0.905 |
| *Zero-expectation controls* | | | | | | | | | |
| 721.221–B*51:01 | Double-KO clone 1 vs. clone 19 | max | 1,406 | +0.359 (0.059) | 2.25 | 174.5 | 0.031 | 0.064 | +0.354 |
| Sanz-Bravo B*27 | P50 batch 2 vs. batch 1 | cont. | 2,843 | −0.129 (0.149) | 0.03 | 108.1 | 0.571 | 0.733 | −0.130 |

[a]Peptide-level heteroskedasticity-robust (HC1) standard errors in parentheses. [b]$\Delta R^2 = R^2_{\text{full}} - R^2_{\text{no } D}$. [c]$D^\top M_Z D$ is the Frisch–Waugh–Lovell residualized design information. [d]Right-tail ($p_{\text{right}}$) and two-sided ($p_{\text{two}}$, based on $|\beta_D|$) permutation probabilities use 1,000 deterministic draws under unified per-fit seeding. Continuous-ERAP2 refits (and standardized $\beta_D \text{sd}(D) \pm \text{SE} \cdot \text{sd}(D)$) for the three non-SILAC ERAP2 contrasts plotted in Figure 4: PF97387 mock vs. ERAP2 $\beta_D = +0.389$ (0.079), $\beta_D \text{sd}(D) = +0.081$ (0.016), $p_{\text{right}}(\beta_D/t/\beta_D \text{sd}(D)) = 0.089/0.054/0.070$; 721.221–HLA-B*51:01 ERAP2 KO $\beta_D = +0.210$ (0.295), $\beta_D \text{sd}(D) = +0.014$ (0.020), $D^\top M_Z D = 6.2$; GM19397 vs. GM19452 $\beta_D = -1.607$ (0.423), $\beta_D \text{sd}(D) = -0.275$ (0.072). Covariate sensitivity checks for A-375 and PF97387 are reported in Table S8; independent out-of-sample Aranha HAP1 contrasts are in Table S9; submotif decompositions are in Table S10.

**Table S3: Simultaneous terminal-residue score ($\beta_D$) and precursor-proxy ($\beta_G$) regression estimates.**

| System | Contrast | $n$ | $\beta_D$ (SE) | $\beta_G$ (SE)[a] | $R^2$ | $\Delta R^2$ (%) | MDE ($\beta_G$)[b] |
| --- | --- | ---: | ---: | ---: | ---: | ---: | ---: |
| Birdshot LCL | HLA-A29 IP, rep. 1 (cont.) | 2,087 | +1.165 (0.149) | +0.323 (0.108) | 0.042 | 2.13 | 0.30 |
| Birdshot LCL | HLA-A29 IP, rep. 2 (cont.) | 1,863 | +1.202 (0.250) | +0.257 (0.141) | 0.058 | 1.17 | 0.40 |
| Birdshot LCL | Pan-HLA IP, rep. 1 (cont.) | 8,011 | +1.318 (0.070) | +0.125 (0.088) | 0.037 | 3.56 | 0.25 |
| Birdshot LCL | Pan-HLA IP, rep. 2 (cont.) | 8,195 | +1.314 (0.083) | +0.305 (0.095) | 0.052 | 2.74 | 0.27 |
| 721.221–B*51:01 | ERAP1 knockout | 1,317 | −0.327 (0.108) | −0.348 (0.117) | 0.080 | 0.68 | 0.33 |
| 721.221–B*51:01 | ERAP2 knockout | 1,382 | +0.195 (0.131) | +0.618 (0.096) | 0.074 | 0.15 | 0.27 |
| 721.221–B*51:01 | Double KO, clone 1 | 1,085 | −0.370 (0.158) | −0.477 (0.164) | 0.127 | 0.40 | 0.46 |
| 721.221–B*51:01 | Double KO, clone 19 | 1,138 | −0.580 (0.151) | −0.182 (0.155) | 0.201 | 0.97 | 0.43 |

[a]$G_p$ indicates predicted poor +1 N-extended precursor presentation (MHCflurry presentation percentile $> 2\%$, mature peptide length $\geq 9$, with unresolved upstream ranks defaulting to 100 in 721.221–HLA-B*51:01 and the Sanz-Bravo B*27 panel). [b]Minimum detectable effect (MDE) is $2.8 \times \mathrm{SE}(\beta_G) = 0.25$–$0.46$ $\log_2$ units across 533–7,538 $G_p = 1$ ligands under the peptide-level HC1 model. Binary $G_p$ in PF97387 ($-0.061 \pm 0.062$) is listed in Table S6.

**Table S4: Hidden-label mono-allelic mixture benchmark of algorithmic allele assignment.**

| | | Equal mixture | | Sample-matched mixture | | |
| --- | --- | ---: | ---: | ---: | ---: | --- |
| Genotype / capture | Allele | Precision | Recall | Precision | Recall | Eligibility ($\geq 0.50$) |
| Birdshot LCL (DK1G8 IP) | A*29:02 | 0.887 | 0.775 | 0.987 | 0.776 | eligible |
| | A*03:01 | 0.975 | 0.757 | 0.981 | 0.758 | eligible |
| | B*40:01 | 0.934 | 0.823 | 0.636 | 0.889 | eligible |
| | B*44:03 | 0.997 | 0.731 | 1.000 | 0.721 | eligible |
| | C*16:01 | 0.827 | 0.315 | 0.262 | 0.308 | excluded |
| | C*03:04 | 0.928 | 0.067 | 0.000 | — | excluded |
| Birdshot LCL (W6/32 IP) | A*29:02 | 0.887 | 0.775 | 0.672 | 0.773 | eligible |
| | A*03:01 | 0.975 | 0.757 | 0.995 | 0.759 | eligible |
| | B*40:01 | 0.934 | 0.823 | 0.830 | 0.821 | eligible |
| | B*44:03 | 0.997 | 0.731 | 1.000 | 0.731 | eligible |
| | C*16:01 | 0.827 | 0.315 | 0.600 | 0.308 | excluded |
| | C*03:04 | 0.928 | 0.067 | 0.000 | 0.000 | excluded |
| A-375 (six alleles) | A*01:01 | 0.999 | 0.824 | 1.000 | 0.823 | eligible |
| | A*02:01 | 0.949 | 0.854 | 0.990 | 0.852 | eligible |
| | B*44:03 | 0.995 | 0.959 | 0.999 | 0.959 | eligible |
| | B*57:01 | 0.982 | 0.637 | 0.939 | 0.643 | eligible |
| | C*06:02 | 0.995 | 0.432 | 0.938 | 0.422 | excluded |
| | C*16:02 | no mono-allelic reference set | | | | unbenchmarked |
| HAP1 (three alleles) | A*02:01 | 0.932 | 0.874 | 0.978 | 0.874 | eligible |
| | B*40:01 | 0.999 | 0.960 | 0.999 | 0.959 | eligible |
| | C*03:04 | 0.974 | 0.810 | 0.885 | 0.812 | eligible |
| PF97387 (108-2C5 IP) | A*29:02 | 0.945 | 0.781 | 0.998 | 0.781 | eligible |
| | B*44:03 | 0.999 | 0.954 | 1.000 | 0.955 | eligible |
| | C*16:01 | 0.942 | 0.714 | 0.418 | 0.702 | excluded |

Median precision and recall over 100 hidden-label resamples from curated mono-allelic reference sets (— denotes undefined recall when zero truth ligands were drawn). Under A-375 sample-matched mixtures, 43.8% of simulated true HLA-C*06:02 ligands remained unassigned.

**Table S5: Within-donor allele-level correlations between reference score $T(h)$ and perturbation response.**

| System | Enzyme | Alleles ($m$) | $\rho_S(T, \mathrm{med}\lvert y\rvert)$ | Exact $p$ | $\rho_S(T, \beta_D)$ | Exact $p$ ($p_{\min}$)[a] |
| --- | --- | ---: | ---: | ---: | ---: | ---: |
| Birdshot LCL, W6/32 IP rep. 1 | ERAP2 | 4 | +0.800 | 0.167 | +0.000 | 0.542 (0.042) |
| Birdshot LCL, W6/32 IP rep. 2 | ERAP2 | 4 | +0.800 | 0.167 | +0.000 | 0.542 (0.042) |
| A-375, ERAP1 allotype 10 vs. 2 | ERAP1 | 4 | +0.400 | 0.375 | +0.400 | 0.375 (0.042) |
| HAP1 (Shapiro), ERAP1 knockout | ERAP1 | 3 | −0.500 | 0.833 | +0.500 | 0.500 (0.167) |

[a]Exact one-sided permutation tests across all $m!$ allele orderings within pan-HLA class I captures retaining $\geq 3$ benchmark-eligible alleles ($\geq 60$ ligands each; $p_{\min} = 1/m!$). In Birdshot W6/32 rows, primary $T_{\mathrm{ERAP2}}(h) = \frac{1}{3}(z(\pi_h) + z(\lambda_h) - z(\rho_h))$ uses three-class fluorogenic weights while $\beta_{D,h}$ uses continuous ERAP2 weights. Reversing the length sign ($T^{(-)}_{\mathrm{ERAP2}}(h) = \frac{1}{3}(z(\pi_h) - z(\lambda_h) - z(\rho_h))$), omitting the length term ($T'_{\mathrm{ERAP2}}(h) = \frac{1}{2}(z(\pi_h) - z(\rho_h))$), or substituting continuous ERAP2 weights ($\pi_{\mathrm{ERAP2,cont}}$) across all three formulas yielded identical rank correlations in both replicates ($\rho_S = +0.800$, exact $p = 0.167$ against $\mathrm{med}|y|$; $\rho_S = +0.000$, exact $p = 0.542$ against $\beta_{D,h}$).

**Table S6: Birdshot SILAC sensitivities, deconvolved subset fits, upstream $G_p^\star$ estimates, and completeness check.**

| System | Specification / subset | $n$ | Estimate (SE)[a] | $R^2$ / frac. | Perm. $p$ / SR / note[b] |
|---|---|---|---|---|---|
| *Birdshot SILAC sensitivities and deconvolved fits (continuous unless noted)* | | | | | |
| HLA-A29 IP Rep. 1 | Three-class (whole) | 2,087 | +0.747 (0.123) | 0.037 ($R^2$) | $p_\beta = 0.063$ |
| HLA-A29 IP Rep. 1 | Binary {R, K} (whole) | 2,087 | +1.096 (0.126) | 0.052 ($R^2$) | 0.005 (2-aa exact) |
| HLA-A29 IP Rep. 1 | Sanz-Bravo {A,K,M,R,Q} | 2,087 | +1.114 (0.091) | 0.080 ($R^2$) | 0.00058 (5-aa exact) |
| HLA-A29 IP Rep. 1 | Both-channel SILAC | 1,970 | +0.783 (0.092) | 0.112 ($R^2$) | $p_\beta = 0.041$, $p_t = 0.005$ |
| HLA-A29 IP Rep. 1 | Eligible allele FE | 1,688 | +1.020 (0.161) | 14.1% whole R/K | $p_\beta = 0.034$ |
| HLA-A29 IP Rep. 1 | HLA-A*29:02 only | 1,329 | +1.602 (0.238) | 5.3% R/K | $p_\beta = 0.029$, $p_t = 0.096$ |
| HLA-A29 IP Rep. 2 | Three-class (whole) | 1,863 | +0.540 (0.175) | 0.051 ($R^2$) | $p_\beta = 0.158$ |
| HLA-A29 IP Rep. 2 | Binary {R, K} (whole) | 1,863 | +1.031 (0.189) | 0.062 ($R^2$) | 0.011 (2-aa exact) |
| HLA-A29 IP Rep. 2 | Sanz-Bravo {A,K,M,R,Q} | 1,863 | +1.087 (0.121) | 0.083 ($R^2$) | 0.00135 (5-aa exact) |
| HLA-A29 IP Rep. 2 | Both-channel SILAC | 1,697 | +0.692 (0.118) | 0.080 ($R^2$) | $p_\beta = 0.059$, $p_t = 0.065$ |
| HLA-A29 IP Rep. 2 | Eligible allele FE | 1,482 | +1.054 (0.313) | 10.7% whole R/K | $p_\beta = 0.031$ |
| HLA-A29 IP Rep. 2 | HLA-A*29:02 only | 1,193 | +1.542 (0.649) | 3.9% R/K | $p_\beta = 0.040$, $p_t = 0.265$ |
| W6/32 pan-HLA Rep. 1 | Whole vs. FE R/K | 8,011 / 6,261 | +1.058 (0.083) | 21.4% / 22.8% | $p_t = 0.001$ |
| W6/32 pan-HLA Rep. 1 | HLA-A*29:02 residual | 393 | +0.648 (0.356) | 14.8% R/K | — |
| W6/32 pan-HLA Rep. 1 | HLA-A*03:01 subset | 1,639 | +0.575 (0.115) | 48.1% R/K | SR = 2.70 |
| W6/32 pan-HLA Rep. 1 | HLA-B*40:01 subset | 1,194 | +1.563 (0.189) | SR = 1.96 | $p_\beta = 0.068$, $p_t = 0.001$ |
| W6/32 pan-HLA Rep. 2 | Whole vs. FE R/K | 8,195 / 6,393 | +1.083 (0.098) | 21.4% / 22.7% | $p_t = 0.007$ |
| W6/32 pan-HLA Rep. 2 | HLA-A*29:02 residual | 316 | +0.667 (0.382) | 19.3% R/K | — |
| W6/32 pan-HLA Rep. 2 | HLA-A*03:01 subset | 1,712 | +0.601 (0.135) | 47.0% R/K | SR = 2.79 |
| W6/32 pan-HLA Rep. 2 | HLA-B*40:01 subset | 1,176 | +1.600 (0.217) | SR = 1.92 | $p_\beta = 0.071$, $p_t = 0.001$ |
| *Isogenic sensitivities, upstream cleavage weights ($G_p^\star$), and resolved-precursor checks* | | | | | |
| A-375 (ERAP1 allo.) | Biological prep, allele FE | 1,135 | +0.631 (0.184) | — | no-FE +0.495 (0.188) |
| A-375 (ERAP1 allo.) | Upstream $G_p^\star$ (allele FE) | 1,494 | +0.203 (0.092) | — | — |
| A-375 (ERAP1 allo.) | HLA-B*44:03 subset | 764 | +1.429 (0.275) | $\Delta R^2 = 4.34\%$ | $I_D = 23.7$, SR = 0.74, $p_R = 0.030$ |
| A-375 (ERAP1 allo.) | HLA-A*02:01 subset | 359 | +1.606 (0.418) | $\Delta R^2 = 3.71\%$ | $I_D = 8.5$, SR = 0.64, $p_R = 0.005$ |
| A-375 (ERAP1 allo.) | HLA-A*01:01 subset | 239 | −0.110 (0.230) | $G_p^\star = +0.719$ | $I_D = 16.6$, SR = 1.04, $p_R = 0.606$ |
| A-375 (ERAP1 allo.) | HLA-B*57:01 subset | 132 | −0.158 (0.531) | $G_p^\star = +0.443$ | $I_D = 2.4$, SR = 0.58, $p_R = 0.736$ |
| HAP1 (Shapiro) | Biological prep, allele FE | 6,038 | +0.530 (0.100) | — | — |
| HAP1 (Shapiro) | $\beta_2$-microglobulin KO excl. | 6,201 | +0.439 (0.097) | 403/19,110 excl. | exact +0.4389 (0.0973) |
| HAP1 (Shapiro) | HLA-B*40:01 subset | 3,451 | +0.891 (0.143) | $G_p^\star = +0.140$ | $p_R = 0.013$, $p_2 = 0.054$ |
| HAP1 (Shapiro) | HLA-A*02 / HLA-C*03 $\beta_D$ | 2,164 / 645 | +0.284 / −0.248 | — | SE 0.165 / 0.247 |
| HAP1 (Shapiro) | Upstream $G_p^\star$ (pool/A*02/C*03) | 6,260 | +0.290 (0.059) | — | A*02 +0.451, C*03 +0.754 |
| PF97387 (ERAP2 gain) | HLA-A*29:02 / binary $G_p$ | 2,435 / 2,911 | +0.201 (0.081) | $G_p = -0.061$ (0.062) | $G_p^\star = +0.005$ (0.061) |
| Sanz-Bravo B*27 Hap8/2 | Resolved +1 upstream only | 3,428 | −0.030 (0.152) | 408 unresolved | vs. full 3,836 in Table S2 |
| 721.221–B*51:01 | ERAP1-KO resolved +1 only | 1,215 | −0.360 (0.112) | 102 unresolved | vs. full 1,317 in Table S2 |
| 721.221–B*51:01 | ERAP2 3-class sd($D$) | 1,382 | sd = 0.231 | 25.5% $w \geq 0.5$ | — |
| 721.221–B*51:01 c1/c19 | Shared-ERAP1 / ERAP1 vector | 959 / 1,406 | +0.381 / +0.389 | — | SE 0.072 / 0.059 |
| *721.221–HLA-B*51:01 ERAP1-knockout completeness check (favorable ERAP1 P1 $w \geq 0.50$)* | | | | | |
| 721.221–B*51:01 | Retained / KO-only / WT-only / neither | 1,317 / 400 / 268 / 657 | — | 29.3% / 31.0% / 37.7% / 30.7% | — |

[a]HC1 standard errors in parentheses. [b]$p_\beta$, $p_t$, and $p_R$ denote right-tail residue-weight permutation probabilities over 1,000 shuffles, and $p_2$ denotes two-sided $|\beta_D|$ permutation probabilities. In Birdshot HLA-A29 IP HLA-A*29:02-only fits, continuous ERAP2 weights ($w \geq 0.5$, arginine only) span 2.7% (Rep. 1) and 1.7% (Rep. 2). In GM19397 vs. GM19452, endogenous ERAP2 peptides were absent across all three GM19397 runs and measured at $5.0–8.8 \times 10^8$ intensity across all three GM19452 runs.

**Table S7: Reference repertoire stability, A-375 assignment denominators, and curated disease-pair spanning percentiles.**

| Metric / allele–enzyme pair | Class / scope | Value | Percentile / notes |
| --- | --- | --- | --- |
| Mono-allelic distinct sequences | 92 classical alleles | 130,606 | 17.8% overall P1 {R, K} (35,752/200,801) |
| Reference P1 {R, K} prevalence | HLA-B*51:01 / HLA-A*03:01 | 0.41% / 38.2% | 7/1,698 and 751/1,965 |
| $T(h)$ Weibull type-6 check | 92 alleles (ERAP1 / ERAP2) | $< 4 \times 10^{-16}$ | Max abs. error vs. archived scores |
| $T(h)$ bootstrap SNR | ERAP1 / ERAP2 | 11.4 / 16.7 | SD / median SE |
| $T(h)$ 687-ligand subsampling $\rho$ | ERAP1 / ERAP2 | 0.992 / 0.996 | Min $n = 687$ |
| A-375 unassigned outcome-eligible | All 6 alleles ($n = 1{,}842$) | 12.6% | 232 unassigned; 348 (18.9%) outside 4 alleles |
| HLA-B*51:01 × ERAP1 | Reported MHC-I-opathy | $S = 52.2\%$ | 83.7th |
| HLA-C*06:02 × ERAP1 | Reported MHC-I-opathy | $S = 45.6\%$ | 69.6th |
| HLA-B*52:01 × ERAP2 | Unreported / published null | $S = 9.3\%$ | 43.5th |
| HLA-B*27:05 × ERAP1 | Reported MHC-I-opathy | $S = 29.5\%$ | 32.6th |
| HLA-A*29:02 × ERAP2 | Reported MHC-I-opathy | $S = 5.1\%$ | 30.4th |
| HLA-B*52:01 × ERAP1 | Unreported / published null | $S = 28.7\%$ | 29.3th |
| HLA-B*51:01 × ERAP2 | Unreported / published null | $S = 0.4\%$ | 6.5th |
| HLA-B*57:01 × ERAP1 | Abacavir tolerance (8-pair sens.) | $S = 38.0\%$ | 37.0th ($\pi_{\text{cont}} = 0.279$, 48.9th) |
| Group means (7-pair) | 4 reported vs. 3 comparator | 54.1 vs. 26.4 (+27.6) | Exact $p = 0.114$ (35 labelings; floor 0.029) |
| Group means (8-pair) | 5 reported vs. 3 comparator | 51.3 vs. 26.4 (+24.9) | Exact $p = 0.125$ (56 labelings; floor 0.018) |
| Continuous $\pi_h$ (7 / 8-pair) | Mean $w$(P1) percentile | 53.3 / 52.6 vs. 32.2 | Exact $p = 0.200$ (35) / $p = 0.179$ (56) |
| Measured-only ERAP1 (7 / 8-pair) | Exclude 4 substituted P1 (A,F,C,Q) | 53.8 / 55.4 vs. 33.7 | Exact $p = 0.229$ (35) / $p = 0.161$ (56) |

**Table S8: SILAC Tobit censoring sensitivities, deduplication check, and covariate sensitivity.**

| Cohort / arm | Model specification | $n$ | $\beta_D$ (SE) | $n_{\text{left}}$ / $n_{\text{right}}$[a] | $\Delta R^2$ (%) | Note |
| --- | --- | ---: | ---: | ---: | ---: | ---: |
| *Birdshot SILAC continuous ERAP2 censoring models (0 deduplication discrepancies across all 4 captures)* | | | | | | |
| DK1G8 A29 Rep. 1 | Primary OLS (with $\log_{10} A_p$) | 2,087 | +1.165 (0.149) | 117 / 0 | 2.13 | dedup diff = 0 |
| DK1G8 A29 Rep. 1 | Left-censored Tobit (with $\log_{10} A_p$) | 2,087 | +1.196 (0.181) | 117 / 0 | — | converged |
| DK1G8 A29 Rep. 1 | Both-channel OLS (with $\log_{10} A_p$) | 1,970 | +0.783 (0.092) | 0 / 0 | 3.00 | −33% vs. primary |
| DK1G8 A29 Rep. 1 | Two-limit Tobit (no $\log_{10} A_p$) | 2,356 | +1.638 (0.266) | 110 / 270 | — | converged |
| DK1G8 A29 Rep. 2 | Primary OLS (with $\log_{10} A_p$) | 1,863 | +1.202 (0.250) | 166 / 0 | 1.17 | dedup diff = 0 |
| DK1G8 A29 Rep. 2 | Left-censored Tobit (with $\log_{10} A_p$) | 1,863 | +1.269 (0.274) | 166 / 0 | — | converged |
| DK1G8 A29 Rep. 2 | Both-channel OLS (with $\log_{10} A_p$) | 1,697 | +0.692 (0.118) | 0 / 0 | 1.53 | −42% vs. primary |
| DK1G8 A29 Rep. 2 | Two-limit Tobit (no $\log_{10} A_p$) | 1,987 | +1.387 (0.347) | 162 / 125 | — | converged |
| W6/32 pan-HLA Rep. 1 | Primary OLS (with $\log_{10} A_p$) | 8,011 | +1.318 (0.070) | 619 / 0 | 3.56 | dedup diff = 0 |
| W6/32 pan-HLA Rep. 1 | Left-censored Tobit (with $\log_{10} A_p$) | 8,011 | +1.369 (0.083) | 619 / 0 | — | converged |
| W6/32 pan-HLA Rep. 1 | Both-channel OLS (with $\log_{10} A_p$) | 7,392 | +0.910 (0.045) | 0 / 0 | 5.01 | −31% vs. primary |
| W6/32 pan-HLA Rep. 1 | Two-limit Tobit (no $\log_{10} A_p$) | 9,469 | +2.541 (0.126) | 614 / 1,460 | — | converged |
| W6/32 pan-HLA Rep. 2 | Primary OLS (with $\log_{10} A_p$) | 8,195 | +1.314 (0.083) | 961 / 0 | 2.74 | dedup diff = 0 |
| W6/32 pan-HLA Rep. 2 | Left-censored Tobit (with $\log_{10} A_p$) | 8,195 | +1.406 (0.096) | 961 / 0 | — | converged |
| W6/32 pan-HLA Rep. 2 | Both-channel OLS (with $\log_{10} A_p$) | 7,234 | +0.837 (0.048) | 0 / 0 | 4.14 | −36% vs. primary |
| W6/32 pan-HLA Rep. 2 | Two-limit Tobit (no $\log_{10} A_p$) | 9,240 | +2.344 (0.131) | 947 / 1,048 | — | converged |
| *Covariate sensitivity (baseline abundance vs. allele fixed effects)* | | | | | | |
| A-375 (ERAP1 cont.) | Full (allele FE + $\log_{10} A_p$) | 1,494 | +0.858 (0.172) | — | 1.73 | $D^\top M_Z D = 51.3$ |
| A-375 (ERAP1 cont.) | No $\log_{10} A_p$, keep allele FE | 1,494 | +1.020 (0.181) | — | 2.27 | — |
| A-375 (ERAP1 cont.) | No allele FE, keep $\log_{10} A_p$ | 1,494 | +0.702 (0.174) | — | 1.15 | — |
| A-375 (ERAP1 cont.) | Neither allele FE nor $\log_{10} A_p$ | 1,494 | +0.838 (0.185) | — | 1.72 | $D^\top M_Z D = 53.4$ |
| PF97387 (ERAP2 3-class) | Full (allele FE + $\log_{10} A_p$) | 2,911 | +0.215 (0.063) | — | 0.29 | $D^\top M_Z D = 259.2$ |
| PF97387 (ERAP2 3-class) | No $\log_{10} A_p$, keep allele FE | 2,911 | +0.187 (0.064) | — | 0.22 | $D^\top M_Z D = 259.5$ |
| PF97387 (ERAP2 3-class) | No allele FE, keep $\log_{10} A_p$ | 2,911 | +0.211 (0.063) | — | 0.28 | $D^\top M_Z D = 260.6$ |
| PF97387 (ERAP2 3-class) | Neither allele FE nor $\log_{10} A_p$ | 2,911 | +0.161 (0.064) | — | 0.16 | $D^\top M_Z D = 261.6$ |

[a] Left-censored Tobit treats deposited 0.01-floor ratios ($\log_2 = -6.644$) as left-censored; two-limit Tobit additionally retains heavy-missing ceiling ratios (100, $\log_2 = +6.644$) as right-censored without baseline $\log_{10} A_p$. The deduplication check confirms zero differing peptides when applying positive wild-type abundance filtering before versus after ascending deduplication.

**Table S9: Independent out-of-sample external validation in Aranha et al. (2026) HAP1 ERAP1-knockout cells under basal and IFN-$\gamma$ conditions.**

| State | Subset | $n$ | $\beta_D$ (SE) | $\Delta R^2$ (%) | $D^\top M_Z D$ | $\beta_{G^\star}$ (SE) | $p_{\text{right}}$[a] | $p_{\text{two}}$[a] | $\Delta\beta_D$ ($p_{\text{int}}$)[b] |
| --- | --- | ---: | ---: | ---: | ---: | ---: | ---: | ---: | ---: |
| Basal (UNT) | Pooled allele FE | 4,704 | +0.235 (0.056) | 0.32 | 265.4 | +0.161 (0.039) | 0.195 | 0.477 | — |
| Basal (UNT) | All peptides | 5,060 | +0.271 (0.053) | 0.44 | 293.5 | +0.178 (0.038) | 0.166 | 0.383 | — |
| Basal (UNT) | HLA-B*40:01 | 2,315 | +0.368 (0.082) | 0.66 | 108.9 | +0.072 (0.053) | 0.100 | 0.275 | — |
| Basal (UNT) | HLA-A*02:01 | 1,474 | +0.186 (0.100) | 0.23 | 100.0 | +0.317 (0.074) | 0.209 | 0.517 | — |
| Basal (UNT) | HLA-C*03:04 | 915 | +0.055 (0.111) | 0.02 | 55.8 | +0.129 (0.091) | 0.355 | 0.889 | — |
| IFN-$\gamma$ | Pooled allele FE | 11,050 | +0.281 (0.034) | 0.47 | 626.3 | +0.248 (0.024) | 0.167 | 0.361 | +0.046 (0.411) |
| IFN-$\gamma$ | All peptides | 11,861 | +0.314 (0.033) | 0.61 | 698.2 | +0.244 (0.024) | 0.104 | 0.221 | — |
| IFN-$\gamma$ | HLA-B*40:01 | 5,538 | +0.453 (0.052) | 1.06 | 261.0 | +0.176 (0.032) | 0.108 | 0.200 | +0.085 (0.320) |
| IFN-$\gamma$ | HLA-A*02:01 | 3,776 | +0.187 (0.054) | 0.23 | 249.1 | +0.391 (0.043) | 0.169 | 0.408 | +0.002 (0.984) |
| IFN-$\gamma$ | HLA-C*03:04 | 1,736 | +0.090 (0.080) | 0.06 | 114.9 | +0.205 (0.066) | 0.354 | 0.831 | +0.035 (0.769) |

PRIDE PXD085470 PEAKS spectral counts evaluated with predefined continuous ERAP1 weights ($D_{\text{ERAP1}}$) and +1 upstream weights ($G_p^\star$) with zero retuning. [a]Right-tail ($p_{\text{right}}$) and two-sided ($p_{\text{two}}$) permutation $p$ values use 1,000 residue-weight shuffles. [b]$\Delta\beta_D$ ($p_{\text{int}}$) reports the IFN-$\gamma$ minus basal slope interaction and two-sided $p$ value from stacked two-condition OLS with peptide-clustered standard errors (15,754 rows across 11,949 peptide clusters pooled).

**Table S10: HLA-B*51:01 P2-anchor submotif regression and symmetric Kitagawa–Oaxaca decompositions.**

| Contrast (encoding) | Submotif | $n$ | Share (%) | $\beta_D$ (SE) | $\Delta R^2$ (%) | $D^\top M_Z D$ | $\Delta\bar{D}_{\text{tot}}$[a] | Within[a] | Comp.[a] |
|---|---|---|---|---|---|---|---|---|---|
| ERAP1 KO (cont.) | All | 1,317 | 100.0 | −0.327 (0.108) | 0.68 | 165.8 | −0.0373 | +0.0104 | −0.0477 |
| ERAP1 KO (cont.) | Pro2 | 687 | 52.2 | +0.425 (0.145) | 1.17 | 93.4 | — | +0.0012 | −0.0565 |
| ERAP1 KO (cont.) | Ala2 | 500 | 38.0 | −0.330 (0.300) | 0.24 | 17.8 | — | −0.0017 | +0.0058 |
| ERAP1 KO (cont.) | Other | 130 | 9.9 | −0.516 (0.396) | 1.29 | 8.8 | — | +0.0109 | +0.0030 |
| ERAP2 KO (3-class) | All | 1,382 | 100.0 | +0.195 (0.131) | 0.15 | 73.5 | +0.0050 | +0.0028 | +0.0022 |
| ERAP2 KO (3-class) | Pro2 | 757 | 54.8 | +0.161 (0.157) | 0.13 | 50.3 | — | +0.0019 | +0.0023 |
| ERAP2 KO (3-class) | Ala2 | 485 | 35.1 | +1.006 (0.378) | 1.00 | 7.2 | — | +0.0008 | +0.0000 |
| ERAP2 KO (3-class) | Other | 140 | 10.1 | −0.280 (0.354) | 0.24 | 5.7 | — | +0.0001 | −0.0002 |
| ERAP2 KO (cont.) | All | 1,382 | 100.0 | +0.210 (0.295) | 0.01 | 6.2 | — | — | — |
| DKO c1 vs. WT (max) | All | 1,085 | 100.0 | −0.370 (0.158) | 0.40 | 141.8 | −0.0628 | +0.0077 | −0.0705 |
| DKO c1 vs. WT (max) | Pro2 | 518 | 47.7 | +0.594 (0.225) | 1.19 | 69.8 | — | — | — |
| DKO c1 vs. WT (max) | Ala2 | 447 | 41.2 | +0.344 (0.497) | 0.09 | 15.2 | — | — | — |
| DKO c1 vs. WT (max) | Other | 120 | 11.1 | −0.356 (0.413) | 0.31 | 10.5 | — | — | — |
| DKO c19 vs. WT (max) | All | 1,138 | 100.0 | −0.580 (0.151) | 0.97 | 146.3 | −0.0524 | +0.0145 | −0.0669 |
| DKO c19 vs. WT (max) | Pro2 | 547 | 48.1 | +0.593 (0.216) | 1.19 | 73.9 | — | — | — |
| DKO c19 vs. WT (max) | Ala2 | 467 | 41.0 | +0.659 (0.464) | 0.38 | 16.4 | — | — | — |
| DKO c19 vs. WT (max) | Other | 124 | 10.9 | −0.457 (0.487) | 0.44 | 9.9 | — | — | — |
| DKO c1 vs. c19 (max) | All | 1,406 | 100.0 | +0.359 (0.059) | 2.25 | 174.5 | — | — | — |
| DKO c1 vs. c19 (max) | Pro2 | 576 | 41.0 | +0.151 (0.086) | 0.51 | 78.6 | — | — | — |
| DKO c1 vs. c19 (max) | Ala2 | 641 | 45.6 | +0.003 (0.167) | 0.00 | 26.1 | — | — | — |
| DKO c1 vs. c19 (max) | Other | 189 | 13.4 | −0.049 (0.225) | 0.03 | 15.8 | — | — | — |
| *Double-knockout encoding sensitivities and $2 \times 2$ factorial interaction ($\Delta_{\text{int},p} = y_{\text{DKO}} - y_{\text{E1KO}} - y_{\text{E2KO}}$)* | | | | | | | | | |
| DKO c1 vs. WT ($w_{\text{sum,class}}$) | All / Pro2 | 1,085/518 | 100/47.7 | −0.343 (0.153) | 0.37 | 151.4 | +0.466 | (0.208) | 82.4 |
| DKO c1 vs. WT ($w_{\text{prod,class}}$) | All / Pro2 | 1,085/518 | 100/47.7 | −0.549 (0.283) | 0.27 | 42.8 | +0.652 | (0.348) | 28.5 |
| DKO c1 vs. WT ($w_{\text{prod,cont}}$) | All / Pro2 | 1,085/518 | 100/47.7 | −6.915 (3.769) | 0.22 | 0.22 | +8.663 | (4.684) | 0.13 |
| DKO c19 vs. WT ($w_{\text{sum,class}}$) | All / Pro2 | 1,138/547 | 100/48.1 | −0.502 (0.146) | 0.77 | 156.4 | +0.506 | (0.198) | 86.9 |
| DKO c19 vs. WT ($w_{\text{prod,class}}$) | All / Pro2 | 1,138/547 | 100/48.1 | −0.769 (0.274) | 0.51 | 44.0 | +0.761 | (0.334) | 29.7 |
| DKO c19 vs. WT ($w_{\text{prod,cont}}$) | All / Pro2 | 1,138/547 | 100/48.1 | −7.682 (3.614) | 0.27 | 0.24 | +11.967 | (4.341) | 0.14 |
| $2 \times 2$ interaction, c1 ($w_{\text{max}}$) | All / Pro2 | 948/451 | 100/47.6 | +0.046 (0.134) | 0.01 | 121.3 | +0.327 | (0.198) | 60.0 |
| $2 \times 2$ interaction, c19 ($w_{\text{max}}$) | All / Pro2 | 982/469 | 100/47.8 | −0.435 (0.164) | 0.65 | 125.6 | −0.073 | (0.230) | 62.7 |

Stratified OLS fits with HC1 standard errors across P2-anchor submotifs in 721.221–HLA-B*51:01 (PRIDE PXD012348). Adding P2-submotif fixed effects to the pooled regressions flips $\beta_D$ positive across all three knockouts (ERAP1 KO $+0.208 \pm 0.124$; DKO c1 $+0.416 \pm 0.189$; DKO c19 $+0.483 \pm 0.183$). [a]Symmetric Kitagawa–Oaxaca columns decompose intensity-weighted $\Delta\bar{D}_{\text{tot}} = \text{Within} + \text{Comp.}$ into within-submotif mean shifts and Pro2/Ala2/Other share redistribution (in detected-count means, ERAP1 KO $\Delta\bar{D}_{\text{tot}} = -0.0115 = +0.0099$ Within $- 0.0215$ Comp., with Within contributions Pro2 $+0.0042$, Ala2 $+0.0057$, and Other $+0.00001$); in the lower block, the final three columns report the Pro2 submotif $\beta_D$, (SE), and $D^\top M_Z D$. In joint two-vector regressions on Pro2, $(\beta_{\text{ERAP1}}, \beta_{\text{ERAP2}}) = (+0.361 \pm 0.313, +0.239 \pm 0.396)$ in clone 1 and $(+0.001 \pm 0.307, +0.822 \pm 0.386)$ in clone 19.

**Table S11: Within-genotype biological replicate-split empirical distributions and within-physicochemical-class permutation benchmarks.**

| Cohort / specification | Design / arms | Splits / $n$ | Med. $\lvert\beta_D\rvert$[a] | P95 $\lvert\beta_D\rvert$[a] | Med. $\lvert t_D\rvert$ | Pert. $\lvert\beta_D\rvert$ (ratio)[b] |
|---|---|---:|---:|---:|---:|---:|
| *Panel A: Within-genotype pairwise biological replicate splits ($y = \log_2(A_{r_i}/A_{r_j})$ within identical genotype arms)* | | | | | | |
| All 7 multi-replicate cohorts | 23 arms × 3 pairs (pair-mean ab.) | 69 splits | 0.150 | 0.515 | 1.89 | — |
| All 7 multi-replicate cohorts | 23 arms × 3 pairs (omit $\log_{10} A$) | 69 splits | 0.141 | 0.531 | 1.92 | — |
| All 7 multi-replicate cohorts | 23 arms × 3 pairs (denom. $\log_{10} A_{r_j}$) | 69 splits | 0.182 | 0.503 | 2.05 | — |
| Aranha HAP1 (PXD085470) | 4 arms (WT/KO × UNT/IFN-$\gamma$) | 12 splits | 0.044 | 0.190 | 1.17 | 0.235, 0.281 (5.3–6.4×) |
| Shapiro HAP1 (PXD056426) | 2 arms (3 bio. preps × 2 DIA inj.) | 6 splits | 0.070 | 0.167 | 1.61 | 0.470 (6.7×) |
| Nikopaschou A-375 (PXD066752) | 2 arms (3 bio. preps × 2 DIA inj.) | 6 splits | 0.133 | 0.205 | 0.88 | 0.858 (6.5×) |
| Sanz-Bravo B*27 (PXD008500) | 5 arms (4 LCLs + P50 batch 2) | 15 splits | 0.139 | 0.558 | 1.28 | 0.080–0.324 (cross-line) |
| Sanz-Bravo PF97387 (PXD007679) | 3 arms (mock, ERAP2, parental) | 9 splits | 0.213 | 0.496 | 1.99 | 0.215 (3-cl.), 0.389 (cont.) |
| Guasp 721.221–B*51:01 (PXD012348) | 5 arms (WT, E1, E2, DKO c1, c19) | 15 splits | 0.225 | 0.583 | 2.38 | 0.425–0.594 (Pro2) |
| Sanz-Bravo GM pair (PXD007679) | 2 arms (GM19397, GM19452) | 6 splits | 0.333 | 0.457 | 3.45 | 0.932 (cross-donor) |
| *Panel B: Within-physicochemical-class permutations (1,000 draws) and binary $\{\mathrm{R, K}\}$-adjusted ERAP2 fits* | | | | | | |
| Birdshot DK1G8 A29 Rep. 1 | Within-class perm. (cont. ERAP2) | 2,087 | $+1.165$ | $p_\beta = 0.031$ | $p_t = 0.033$ | $p_{\beta\mathrm{sd}} = 0.029$ |
| Birdshot DK1G8 A29 Rep. 2 | Within-class perm. (cont. ERAP2) | 1,863 | $+1.202$ | $p_\beta = 0.050$ | $p_t = 0.055$ | $p_{\beta\mathrm{sd}} = 0.049$ |
| Birdshot DK1G8 A29 Rep. 1 | Control for $\mathbb{I}(p_1 \in \{\mathrm{R, K}\})$ | 2,087 | $+0.264$ (0.209) | $p_\beta = 0.241$ | $\beta_{\mathrm{RK}} = +0.940$ | (0.178) |
| Birdshot DK1G8 A29 Rep. 2 | Control for $\mathbb{I}(p_1 \in \{\mathrm{R, K}\})$ | 1,863 | $+0.365$ (0.347) | $p_\beta = 0.312$ | $\beta_{\mathrm{RK}} = +0.838$ | (0.264) |
| Birdshot W6/32 Rep. 1 / Rep. 2 | Control for $\mathbb{I}(p_1 \in \{\mathrm{R, K}\})$ | 8,011/8,195 | $-0.027/-0.240$ | $p_\beta \geq 0.71$ | $+1.323/+1.528$ | (0.091/0.104) |
| Shapiro HAP1 (allele FE) | Within-class perm. (cont. ERAP1) | 6,260 | $+0.470$ | $p_\beta = 0.042$ | $p_t = 0.147$ | $p_{\beta\mathrm{sd}} = 0.148$ |
| Shapiro HAP1 (HLA-B*40:01) | Within-class perm. (cont. ERAP1) | 3,451 | $+0.891$ | $p_\beta = 0.032$ | $p_t = 0.156$ | $p_{\beta\mathrm{sd}} = 0.164$ |
| Nikopaschou A-375 (allele FE) | Within-class perm. (cont. ERAP1) | 1,494 | $+0.858$ | $p_\beta = 0.129$ | $p_t = 0.340$ | $p_{\beta\mathrm{sd}} = 0.299$ |
| Aranha HAP1 UNT / IFN-$\gamma$ (B*40:01) | Within-class perm. (cont. ERAP1) | 2,315/5,538 | $+0.368/+0.453$ | 0.105/0.161 | 0.199/0.250 | 0.204/0.247 |
| Guasp 721.221–B*51:01 (Pro2) | Within-class perm. (cont. ERAP1) | 687 | $+0.425$ | $p_\beta = 0.250$ | $p_t = 0.088$ | $p_{\beta\mathrm{sd}} = 0.079$ |

[a] In Panel A, each 3-replicate (or 3-biological-preparation) arm yields $\binom{3}{2} = 3$ pairwise splits; cohort rows report pair-mean abundance adjustment $\log_{10}((A_{r_i} + A_{r_j})/2)$, which avoids single-replicate denominator coupling (overall mean $\beta_D = -0.048$, $\mathrm{SD} = 0.259$). [b] Perturbation $|\beta_D|$ (ratio) compares the observed between-arm perturbation slope against the cohort's median within-arm replicate-split $|\beta_D|$. In Panel B, within-class permutations shuffle residue weights within four physicochemical blocks: basic $\{\mathrm{R, K, H}\}$, acidic $\{\mathrm{D, E}\}$, polar $\{\mathrm{S, T, N, Q, C, G, P}\}$, and hydrophobic $\{\mathrm{A, V, I, L, M, F, Y, W}\}$ (seed 20,261,121, 1,000 draws).

**Table S12: Summary of mathematical notation, peptide-level features, and statistical quantities.**

| Symbol | Name | Biological and statistical definition |
| --- | --- | --- |
| $p$, $p_1$, $\lvert p\rvert$, $u(p)$ | Peptide sequence and flank | Eluted 8–14-mer HLA class I peptide $p$ with N-terminal (P1) amino acid $p_1$, length $\lvert p\rvert$ (also $\mathrm{len}_p$), and immediate upstream (+1) flanking amino acid $u(p)$ in the human proteome. |
| $A_{\mathrm{low},p}$, $A_{\mathrm{high},p}$, $A_p$ | Quantified MS abundance | Measured mass-spectrometry abundance of peptide $p$ in the lower-activity (knockout or hypoactive) and higher-activity (wild-type or reference) arms; $A_p = A_{\mathrm{high},p}$ enters as the baseline abundance covariate $\log_{10} A_p$. |
| $y_p$ | $\mathrm{Log}_2$ abundance shift | Per-ligand outcome $y_p = \log_2(A_{\mathrm{low},p}/A_{\mathrm{high},p})$; positive values indicate higher relative abundance when enzyme activity is reduced or lost. |
| $w(a) \in [0, 1]$ | Cleavage weight vector | Published in vitro relative initial cleavage speed for N-terminal amino acid $a$, normalized to 1.0 for the fastest residue ($w_{\mathrm{ERAP1}}^{\mathrm{cont}}$, $w_{\mathrm{ERAP2}}^{\mathrm{cont}}$, $w_{\mathrm{ERAP2}}^{\mathrm{class}}$, $w_{\mathrm{max}}$, $w_{\mathrm{sum,class}}$, $w_{\mathrm{prod,class}}$, $w_{\mathrm{prod,cont}}$). |
| $D_p$ | Terminal-residue feature | Peptide $p$'s N-terminal cleavage weight $D_p = w(p_1)$ assigned from the enzyme's predefined weight vector. |
| $G_p$, $G_p^{\star}$ | Precursor-generation proxies | Binary indicator $G_p = \mathbb{I}(\mathrm{rank}_h(u(p) \cdot p) > 2.0\% \wedge \lvert p\rvert \geq 9)$ that the +1 extended precursor binds HLA poorly on its own (requiring trimming to bind), or continuous upstream cleavage weight $G_p^{\star} = w(u(p))$. |
| $\beta_D$, $\beta_G$, $\beta_{G^{\star}}$ | Conditional OLS slopes | Partial regression slopes of $y_p$ on $D_p$, $G_p$, and $G_p^{\star}$ adjusting for length, $\log_{10} A_p$, and (in multi-allelic models) donor HLA allele fixed effects, with HC1 robust SEs. |
| $D^{\top} M_Z D$, $\Delta R^2$, SR | Design information and spread | Residualized P1 variation $D^{\top} M_Z D$ after projecting out covariates $Z$ ($M_Z = I - Z(Z^{\top} Z)^{-1} Z^{\top}$); incremental variance $\Delta R^2 = R^2_{\mathrm{full}} - R^2_{\mathrm{no}\,D}$; outcome-blind spread ratio $\mathrm{SR} = \mathrm{sd}(D)/\mathrm{median}\,\mathrm{sd}(D_{\mathrm{perm}})$. |
| $\pi_h$, $\lambda_h$, $\rho_h$, $T_e(h)$ | Baseline allele features | Mono-allelic reference summaries for allele $h$: mean P1 susceptibility $\pi_h$, long-peptide fraction $\lambda_h$ ($\lvert p\rvert \geq 10$), precursor self-sufficiency $\rho_h$, and standardized composite score $T_e(h) = \frac{1}{3}(z(\pi_h) + z(\lambda_h) - z(\rho_h))$. |
| $S(h, e)$, $P_S(h, e)$ | Repertoire P1 spanning | Fraction of allele $h$'s mono-allelic reference ligands starting with an enzyme-favorable P1 residue and its within-enzyme percentile across 92 alleles. |
| $\Delta_{\mathrm{int},p}$ | $2 \times 2$ factorial interaction | Non-additive double-knockout contrast $\log_2(A_{\mathrm{DKO},p}/A_{\mathrm{WT},p}) - \log_2(A_{\mathrm{E1KO},p}/A_{\mathrm{WT},p}) - \log_2(A_{\mathrm{E2KO},p}/A_{\mathrm{WT},p})$ in 721.221–HLA-B*51:01. |
| $\Delta \bar{D}$ | Kitagawa–Oaxaca shift | Repertoire-mean shift $\bar{D}_{\mathrm{KO}} - \bar{D}_{\mathrm{WT}}$ decomposed into within-submotif trimming and Pro2/Ala2/Other compositional share redistribution. |
